# Carbon dioxide regulates thermogenesis and metabolism through a central perfusion-dependent mechanism

**DOI:** 10.64898/2026.12.17.774809

**Authors:** Dorothea Ziemens, Marius Richter, Tim Marquardsen, Nina Feller, Lena Kleindienst, Ákos Menyhárt, Riccardo Dore, Anna Lena Cremer, Isabel Heyde, Mostafa Aakhte, Beate Lembrich, Anne-Sophie Gutt, Andreea Constantinescu, Jan Huisken, Nina Wettschureck, Vincent Prevot, Ruben Nogueiras, Heiko Backes, Henrik Oster, Rebecca Oelkrug, Jens Mittag, Eszter Farkas, Helge Mueller-Fielitz, Markus Schwaninger, Jan Wenzel

## Abstract

Body temperature and metabolism are tightly regulated, with several complementary mechanisms securing homeostasis. Although several metabolites have been described to affect thermogenesis, one of the key metabolic byproducts of energy metabolism, carbon dioxide (CO_2_), has not been implicated in the regulation of body temperature so far.

Here we show that CO_2_ decreases thermogenesis in the brown adipose tissue (BAT) of mice by regulating neurons in the brainstem area raphe pallidus (RPa). Using several *in vivo* approaches, we found that, specifically, D2R-positive neurons in the RPa are inhibited by CO_2_ or a local administration of protons. When we inhibited the cerebral perfusion response to CO_2_ by deleting Gα_q/11_ proteins in brain endothelial cells, CO_2_ accumulated in the brain and had amplified effects on thermogenesis, leading to a stronger reduction of BAT activity and body temperature. Penetrating arterioles in that region dilate upon acidification, and mice lacking the perfusion response to CO_2_ specifically in the RPa show a stronger decrease in BAT temperature. In addition, impaired cerebrovascular reactivity not only affects the acute effects of CO_2_, but also leads to reduced baseline pH levels and cFOS expression in the RPa. Furthermore, mice lacking cerebrovascular reactivity to CO_2_ exhibit a shift towards a metabolic dysbalance shown by higher fat mass and insulin resistance.

Overall, we demonstrate that exposure to CO_2_ decreases body temperature by inhibiting BAT activity via D2R^+^ neurons of the raphe pallidus. Impaired cerebrovascular reactivity, as occurs in metabolic and vascular disorders, favors accumulation of CO_2_ in the brain and thus enhances the decrease in BAT temperature upon stimulation, suggesting clinical relevance of the central CO_2_ effect on metabolism.

**Highlights:**

- Carbon dioxide reduces body temperature by inhibiting brown adipose tissue thermogenesis.
- Shifting the pH in the raphe pallidus is sufficient to inhibit thermogenesis.
- Cerebrovascular reactivity is required to remove carbon dioxide from the brain.
- Impaired cerebrovascular reactivity amplifies temperature reduction by carbon dioxide and affects peripheral metabolism.

**Graphical Abstract:** 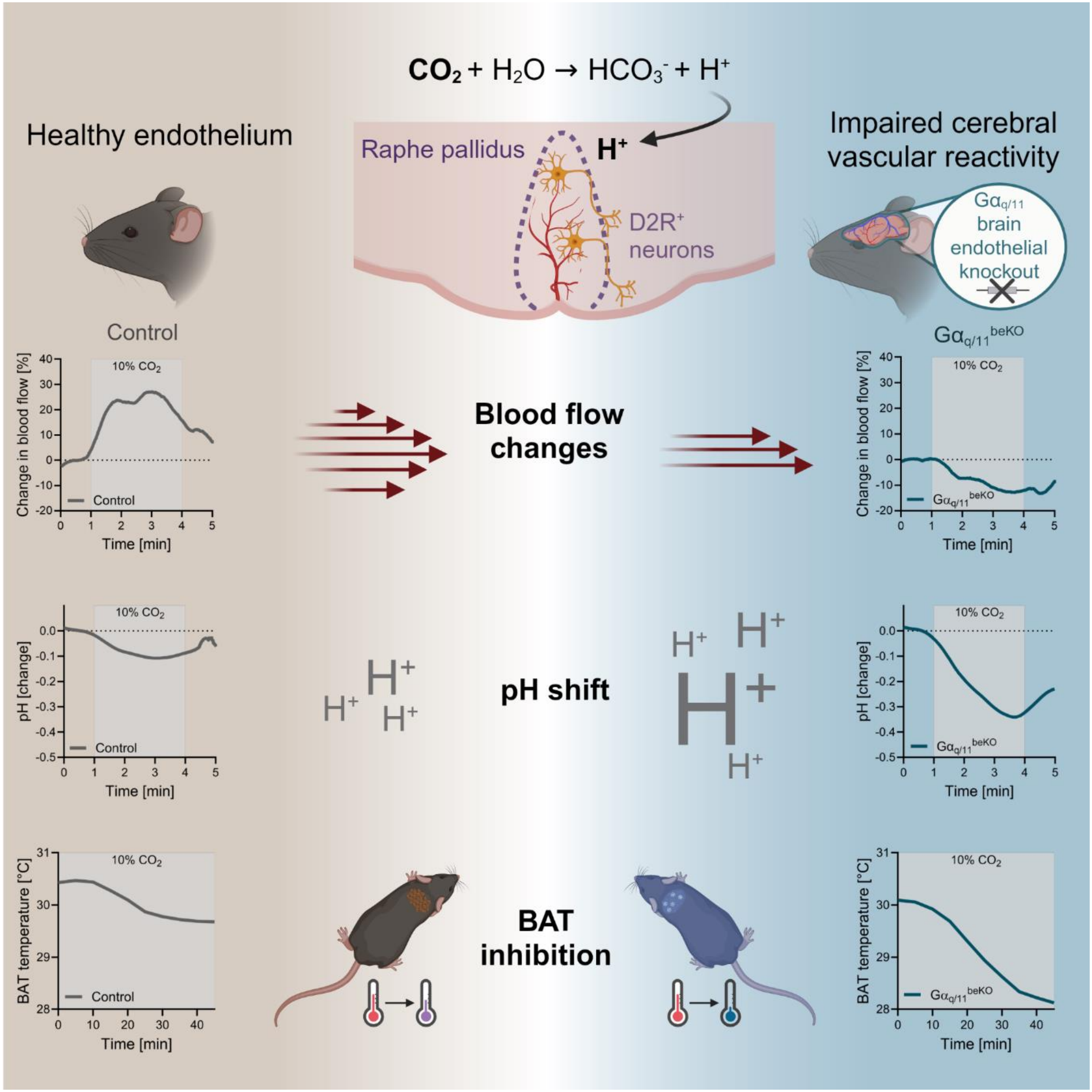

## Introduction

The maintenance of a stable body temperature in homeothermic mammals, including humans, is tightly regulated by several complementary processes^1^. Numerous processes such as shivering, sweating, skin perfusion, and brown adipose tissue (BAT) activity have been identified as being involved in temperature regulation, most of which are driven by the central nervous system^1^. The thermoregulatory network mainly includes brain regions of the hypothalamus, with the preoptic area serving as a main sensor and integrator of temperature regulation^2^, interacting with a plethora of other brain regions involved in body temperature adaptations under various circumstances, including the *raphe pallidus*^2^. Since core temperature regulation is one of the most critical and energy-consuming physiological functions, complex and complementary behavioral and autonomic responses are established to keep it within the desired range^1,2^. Failures or overloads in this tight control could lead to life-threatening conditions of dysregulated body temperature, such as high fever, hypothermia, or heat stroke^3^. Depending on localization and intrinsic heat production, temperature differs slightly between organs, with brain temperature being higher than peripheral body temperature under physiological conditions^4,5^, presumably due to its high energy metabolism^4,6^. Although several metabolites that are generated during increased cellular activity, like succinate and adenosine, have been described to affect thermogenesis through central mechanisms^7,8^, one of the key metabolic byproducts of energy metabolism, carbon dioxide (CO_2_), has not been implicated in the regulation of body temperature so far.

CO_2_ is the major end product of energy-producing pathways such as glycolysis or the Krebs cycle, in all eukaryotic cells^9^. Physiological adaptations regulate the levels of CO_2_ in the circulation and tissue to maintain pH homeostasis^10^. However, there are several diseases and pathological conditions under which blood levels of CO_2_ can increase dramatically, such as acute asthma attacks, chronic obstructive pulmonary disease (COPD), and sleep apnea. Besides regulating breathing, CO_2_ also induces behavioral states like anxiety, sleep arousal, and aversion^10-12^ to reduce exposure and accumulation of CO_2_ in the body. These acute responses following CO_2_ exposure are centrally regulated. Several brainstem areas are involved in sensing and integrating the response to CO_2_ ^10^. Among them, the dorsal raphe nucleus and the parabrachial nucleus are involved in the arousal from sleep induced by CO_2_ ^13,14^; the retrotrapezoid nucleus, the rostral medullary raphe, and the nucleus tractus solitarii complex are part of the regulatory network altering respiration in response to CO_2_ ^15-17^, and the bed nucleus of the stria terminalis is involved in anxiety-related behavior evoked by hypercapnia^18^. Interestingly, some of the brainstem and forebrain areas that mediate CO_2_ effects are involved in energy metabolism and temperature regulation as well^19,20^.

In addition to its behavioral effects, CO_2_ stimulates perfusion in the brain. This phenomenon, called cerebrovascular reactivity, is often clinically used to assess the capacity to increase cerebral perfusion^21^. A loss of cerebrovascular reactivity to CO_2_ has been found in several diseases, including diabetes^22^, obesity^23^, or dementia^24^, and can even be predictive of stroke risk^25^. Interestingly, the same diseases are associated with disturbed thermoregulation^26-28^. We recently introduced a mouse model with impaired cerebrovascular reactivity to CO_2_ due to the brain endothelial-specific deletion of Gα_q/11_ signalling^29^. This intracellular pathway mediates the effect of the proton receptor GPR4. Following CO_2_ exposure, these animals exhibited distinct behavioral changes, highlighting a regulatory role for perfusion responses in CO_2_-evoked brain activity^29^.

Here, we show that the pivotal metabolic end product CO_2_ lowers body temperature by affecting the BAT-mediated thermoregulation via the raphe pallidus. In addition, brain endothelial-specific Gα_q/11_ deletion and impaired cerebrovascular reactivity lead to an accumulation of protons and aggravate CO_2_-induced inhibition of thermogenesis in mice, having long-term consequences for body composition and glucose metabolism.

## Results

### Carbon dioxide decreases body temperature via the brown adipose tissue

To examine the effects of hypercapnia on body temperature, we exposed mice to 10% CO_2_ in their home cage. Using implanted radiotelemetry probes, we determined the core temperature and found a significant decrease after 45 min of stimulation (Figure 1A). Since one of the main drivers of temperature regulation in mice is thermogenic fat^30^, we recorded the skin temperature over the interscapular brown adipose tissue (iBAT) using an infrared camera (Figure 1B). Indeed, iBAT temperature decreased by a similar amount of approximately 2 °C, as shown for the body temperature before (Figure 1C). By plotting the temperature curves and comparing their kinetics (Figures 1D, E), we found that heat loss of the iBAT preceded the temperature decrease of the body core, implicating a causal and sequential relationship. We did not detect heat loss through tail vein dilation, an alternative way to reduce body temperature in mice^1^, upon CO_2_ exposure (Supplemental Figures 1A, B). Although mice move less during the early phase (Supplemental Figures 1C, D), reduction of activity in response to CO_2_ is unlikely to have such a strong and acute effect on body temperature.

**Figure 1.**
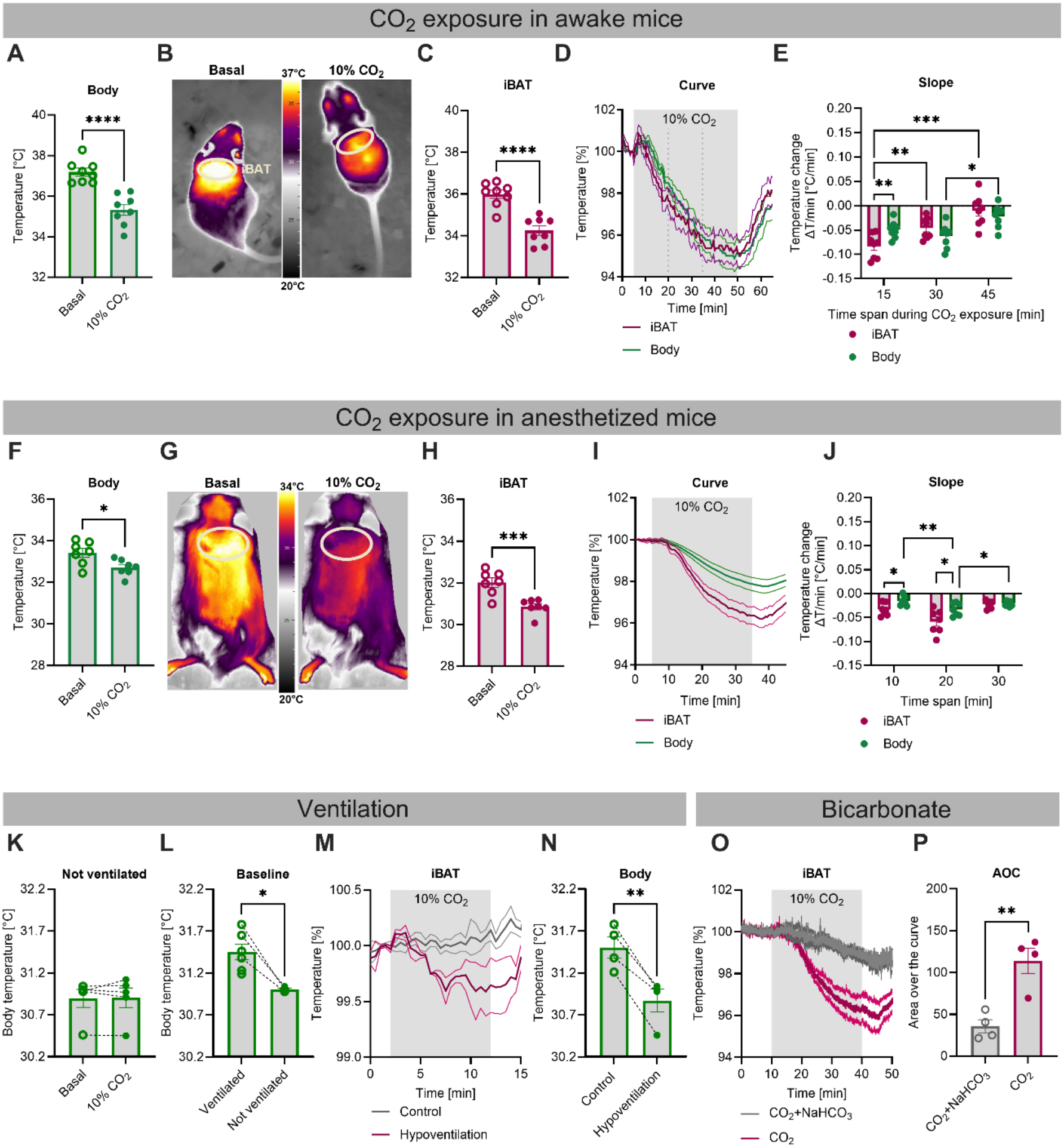
Carbon dioxide decreases body temperature via the interscapular brown adipose tissue. (**A**) Body temperature before and after a 45-minute 10% CO_2_ exposure was measured using implanted thermosensors (n=8). (**B**) Exemplary images of infrared camera recordings of mice before and after CO_2_ exposure. The region over the interscapular brown adipose tissue (iBAT) is marked. (**C**) Temperature over the iBAT before and after CO_2_ exposure (n=8). (**D**) Time course of body and iBAT temperature during CO_2_ exposure (n=8), (**E**) from which the slope was calculated in 15-minute bouts for the period of exposure. (**F**) Body temperature before and after a 30-minute 10% CO_2_ exposure was measured in anesthetized and artificially ventilated mice using a rectal probe (n=7). (**G**) Exemplary images of infrared camera recordings of mice before and after CO_2_ exposure under anesthesia. The region over the iBAT is marked. (**H**) Temperature over the iBAT before and after CO_2_ exposure (n=7). **(I)** Time course of body and iBAT temperature during CO_2_ exposure (n=7), (**J**) from which the slope was calculated in 10-minute bouts for the period of exposure. (**K**) Body temperature was measured before and after CO_2_ exposure in anesthetized but not ventilated mice (n=5). (**K**) Baseline body temperature with and without artificial ventilation in anesthetized mice (n=6). (**M**) Time course of the iBAT temperature measurement during induced hypoventilation (75 breaths per minute) (n=3). (**N**) Body temperature measurement after 10 min of hypoventilation (n=4). (**O**) Curves of iBAT temperature during CO_2_ exposure with and without prior bicarbonate injections (2 mmol/g body weight, 15 min before CO_2_) and (**P**) the area over the curve (n=4). Data are presented as mean ± S.E.M. Statistics: Unpaired t-test (A,C,F,H,P), 2-way ANOVA with Tukey’s multiple comparisons test (E,J), paired t-test (L,N). * p<0.05, ** p<0.01, *** p<0.001, **** p<0.0001. Detailed information on the exact test statistics is provided in Supplemental Data Table 2.

One key mechanism controlling iBAT activity is the regulation of uncoupling protein 1 (UCP1), which is essential to mediate cold-induced thermogenesis^31^. However, *Ucp1* mRNA or UCP1 protein levels were not altered in iBAT of mice exposed to 10% CO_2_ (Supplemental Figures 1E, F). The same was true for the expression of the early-responding genes *Adrb3* and *Dio2* in the iBAT of CO_2_-treated mice (Supplemental Figure 1G, H).

A key physiological response to CO_2_ is an increase in respiratory activity to remove CO_2_ from the body and prevent hypercapnia. To ventilate mice, we developed a method to maintain iBAT activity under anesthesia. Many general anesthetics induce body temperature loss and inactivation of iBAT thermogenesis in mice ^32-34^. Indeed, we found that commonly used anesthetic agents such as pentobarbital or the combination of ketamine and xylazine lowered iBAT activity so much that CO_2_ effects could not be investigated (Supplemental Figures 1I, J), while activation by norepinephrine was still effective (Supplemental Figure 1K). However, the use of tribromoethanol as an anesthetic enabled a basal iBAT activity, which could be decreased by CO_2_ (Supplemental Figures 1I, J). Again, activation with norepinephrine was still possible, suggesting an active but not maximally activated iBAT under anesthesia with tribromoethanol (Supplemental Figure 1K).

Having established a technique to allow manipulation of iBAT activity by CO_2_ under anesthesia, we again examined body temperature and iBAT temperature kinetics. As shown before in awake mice, a drop in iBAT temperature preceded heat loss in the body core (Figures 1F-J). Interestingly, this temperature drop was absent in mice that were not artificially ventilated (Figure 1K), suggesting that endogenous hypercapnia due to anesthesia-induced respiratory depression is sufficient to inhibit iBAT activity. Ventilating mice that were measured at spontaneous breathing beforehand indeed showed an increased body temperature after starting artificial ventilation (Figure 1L). To confirm this finding, we hypoventilated mice under anesthesia, which led to increased CO_2_ concentrations in the exhaled gas (Supplemental Figure 1L) and subsequently to reduced body and iBAT temperatures (Figures 1M, N, Supplemental Figure 1L, M). CO_2_ is rapidly converted into carbonic acid in the blood, resulting in increased proton concentrations. Buffering protons by injecting bicarbonate intraperitoneally diminished the iBAT response to CO_2_ (Figures 1O, P), indicating that protons mediate thermogenic inhibition. In conclusion, we demonstrated that exposure to CO_2_, one of the primary byproducts of energy metabolism, results in a reduction in body temperature by inhibiting thermogenic fat tissue in mice.

### The raphe pallidus is involved in the CO_2_-induced inhibition of the iBAT

To elucidate the origin of the reduction in body temperature upon CO_2_ exposure, we examined systemic factors known to be involved in thermoregulation. However, we did not find any differences in triglycerides, lactate, or thyroid hormones (Supplemental Figures 2A-D), but corticosterone increased during exposure (Supplemental Figure 2E), potentially reflecting a stress or fear response to CO_2_^12^. Although corticosterone might be involved in thermoregulation^35,36^, the transcriptional effects of corticosterone are not expected to occur so quickly. Therefore, we investigated neuronal effects of CO_2_ in brain regions known to affect body temperature (Figure 2A)^2^. We exposed mice to CO_2_ and determined cFOS expression, an immediate-early gene indicating neuronal activation (Figure 2B)^37^. As expected, cFOS was strongly increased in the retrotrapezoid nucleus (RTN), a region essential for the respiratory response to CO_2_^38^ (Figure 2B, C). Brain regions that form the thermoregulatory network include hypothalamic areas such as the preoptic area (POA) and the dorsomedial hypothalamus (DMH), and brainstem areas like the nucleus of the solitary tract (NTS) and the raphe pallidus (RPa). Interestingly, we found a tendency towards reduced cFOS expression in all areas, with a significant reduction in the RPa after 45 min of CO_2_ exposure compared to air treatment (Figures 2B, D-G). The involvement of this area is supported by the fact that it is directly connected autonomic neurons innervating the iBAT, as demonstrated by retrograde tracing using a pseudorabies approach (Figure 2H). In the RPa, several neuronal subpopulations affect thermoregulation, among them serotonergic neurons^19^ and neurons positive for dopamine receptor 2 (D2R^+^)^39^. Therefore, we stained for these neuronal subpopulations using cFOS as an activity marker and phosphorylated pyruvate dehydrogenase (pPDH), which was recently shown to indicate inactivated neurons^40^. Serotonergic tryptophan hydroxylase-positive (TPH)^+^ neurons were not affected (Figure 2K, Supplemental Figures 2F, G), but, interestingly, the D2R^+^ neuronal subpopulation was inactivated by CO_2_ exposure as shown by increased pPDH and decreased cFOS staining (Figures 2I-L), suggesting its involvement in the reduction of iBAT activity as shown before^39^. Most of the effects of CO_2_ are mediated by an increased concentration of protons^9^. To test the effect of acidification of the RPa, we microinjected a small volume of acid solution into the RPa marked with a fluorescent dye (Figure 2M). Indeed, a pH shift in the RPa led to a reduction in iBAT activity compared to control injections in anesthetized mice (Figures 2N, O), confirming the role of the RPa in mediating the CO_2_-induced inhibition of iBAT thermogenesis.

**Figure 2.**
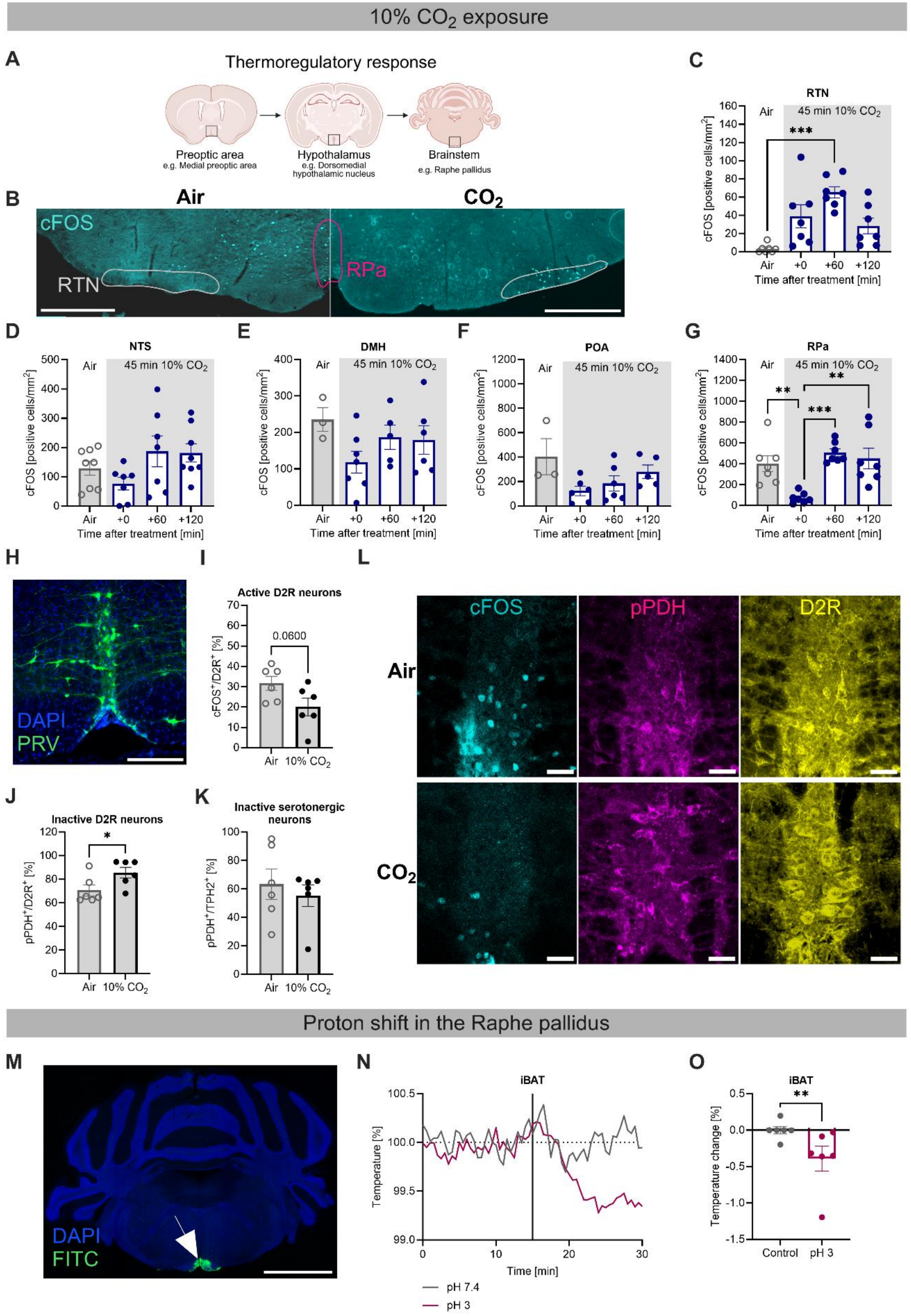
CO_2_-induced inhibition of the iBAT involves the raphe pallidus. (**A**) Scheme of brain regions that are involved in the central regulation of thermogenesis. (**B**) Representative images of cFOS staining of animals exposed to air (left) or CO_2_ (right) in the brainstem; marked are the retrotrapezoid nucleus (RTN, white) and the raphe pallidus (RPa, pink). Scale bar, 500 µm. (**C-G**) Number of cFOS-positive cells in the (C) RTN (n=7), (D) nucleus tractus solitarii (NTS, n=7-8), (E) dorsomedial hypothalamus (DMH, n=3-7), (F) preoptic area (POA, n=3-6), and (G) the RPa (n=7) of mice exposed to air or 10% CO_2_ for 45 min and an additional delay of 0, 60 or 120 min. (**H**) Representative image of a GFP-expressing pseudorabies virus (PRV) injected into the iBAT indicating retrograde tracing to the RPa. Scale bar, 250 µm. (**I-K**) Quantification of (I) cFOS^+^/D2R^+^ (n=6), (J) pPDH^+^/D2R^+^ (n=6) and (K) pPDH^+^/TPH2^+^ (n=6) cells in the RPa, indicating activated (cFOS^+^) or inactivated (pPDH^+^) neurons positive for the dopamine receptor 2 (D2R) or the tryptophan hydroxylase (TPH^+^, marker for serotonergic neurons. (**L**) Representative images of the cFOS, pPDH and D2R staining in controls (Air) and CO_2_-exposed mice. Scale bar, 50 µm. (**M**) Representative image of the injection side in the RPa with FITC dextran-labelled aCSF. Scale bar, 2 mm. (**N**) Representative curve of the iBAT temperature during a control injection and the injection of aCSF with a pH set at 3.0. (**O**) Percentage temperature change over the iBAT 30 min after injection (n=6). Statistics: One-way ANOVA with Tukey’s multiple comparisons (C,D,E,F,G), Unpaired t-test (I,J,K,O). Data are presented as mean ± S.E.M. * p<0.05, ** p<0.01, *** p<0.001. Detailed information on the exact test statistics is provided in Supplemental Data Table 2.

### Impaired cerebrovascular activity reduces brain pH and affects thermogenesis with CO_2_

CO_2_ not only affects neuronal activity in the brain but also induces a strong increase in cerebral perfusion that is mediated by a decrease in pH^29,41,42^. Indeed, injection of a similar amount of acidic solution into the cortex, as done before in the RPa, induced a strong perfusion increase detected by laser Doppler flowmetry (Supplemental Figure 2H). The increase in blood flow is thought to lower CO_2_ concentrations and maintain a constant pH level, but this assumption has not been formally tested. Here, we made use of a recently established mouse model of impaired cerebrovascular reactivity to CO_2_^29,43^. These mice lack the Gα_q/11_ signalling pathway in brain endothelial cells after tamoxifen injection (Gα_q/11_^beKO^ mice), leading to a diminished blood flow response to CO_2_ (Figure 3A). We measured the pH shift upon CO_2_ exposure using proton-sensitive microelectrodes in parallel with blood flow recordings in anesthetized mice. As expected, pH decreased during CO_2_ exposure by around 0.1 pH units (Figure 3B). Interestingly, Gα_q/11_^beKO^ mice showed a marked aggravation of this effect compared to control mice (Figures 3B, C). This finding strongly emphasises the need for functionally intact cerebral blood flow in order to remove accumulated CO_2_ and counteract acidosis in the brain. Since stronger brain acidification might affect CO_2_-induced temperature regulation, we exposed Gα_q/11_^beKO^ and control mice to CO_2_ and measured iBAT temperature as previously. Again, CO_2_ induced a decrease in iBAT temperature in control mice, and this effect was much more pronounced in Gα_q/11_^beKO^ mice (Figures 3D-F). A reduced core body temperature already after 15 min of CO_2_ exposure confirmed the increased CO_2_ effects (Figure 3G). As a measure of body temperature, we examined eye temperature after 45 minutes of exposure, which was shown to correlate well with body core temperature in other studies^44^. Indeed, eye temperature of Gα_q/11_^beKO^ mice was lower than that of control mice after CO_2_ exposure (Figure 3H), suggesting an essential role of cerebrovascular reactivity in maintaining acid-base balance in the brain and preventing temperature loss upon CO_2_ increase.

**Figure 3.**
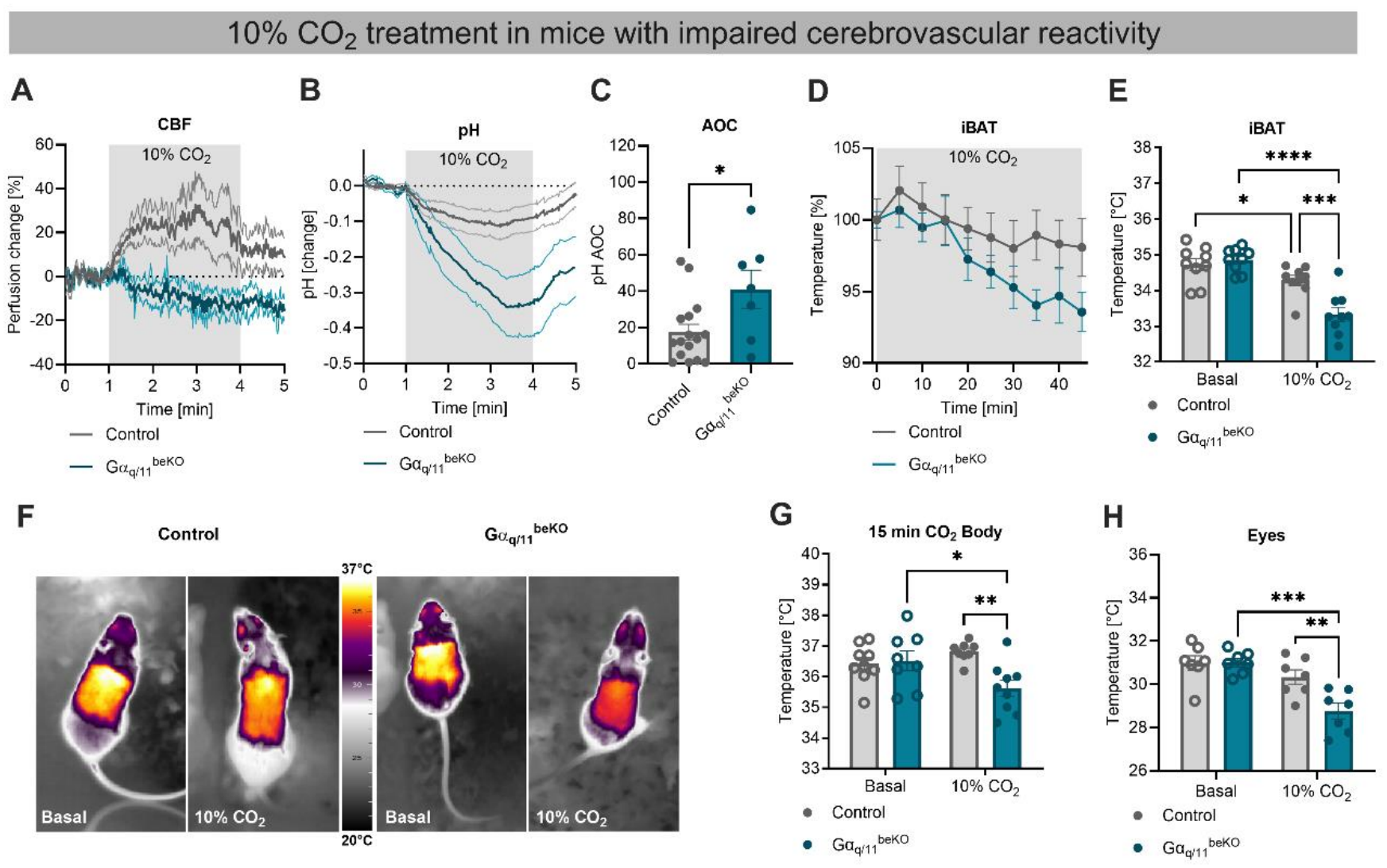
Impaired CO_2_-induced cerebrovascular activity reduces brain pH and affects thermogenesis. (**A**) Measurement of cerebral blood flow (CBF) during a 3-min CO_2_ exposure in control and Gα_q/11_^beKO^ mice (n=4-7). (**B**) Cortical pH measurements during a 3-min CO_2_ exposure (n=7-16). (**C**) Area over the curve (AOC) of (B) (n=7-16). (**D**) Time course of iBAT temperature during a 45-min CO_2_ exposure in control and Gα_q/11_^beKO^ mice (n=7). (**E**) iBAT temperature of the animals at the end of a 10% CO_2_ exposure (n=9). (**F**) Representative infrared camera recordings before and at the end of 45 min CO_2_ exposure. (**G**) Body temperature after 15 min CO_2_ exposure (n=9). (**H**) Corresponding eye temperature measured in infrared camera recordings before and after 15 min of CO_2_ (n=9). Statistics: Unpaired t-test (C), 2-way ANOVA with uncorrected Fisher’s LSD (E,G,H). Data are presented as mean ± S.E.M. * p<0.05, ** p<0.01, *** p<0.001, **** p<0.0001. Detailed information on the exact test statistics is provided in Supplemental Data Table 2.

### Impaired cerebrovascular reactivity in the RPa alters temperature regulation

Cerebrovascular reactivity to CO_2_ depends on endothelial Gα_q/11_ signaling^29^. However, the nature of vessel responses varies between brain regions, with most of the vessels dilating in response to CO_2_^29,45^. Arterioles comprise a part of the vascular tree highly affected by CO_2_^29,46^. Using light-sheet microscopy of cleared brain tissue^47^ (Supplemental Figures 3A, B), we observed that the main arterioles in the RPa penetrate from the ventral site of the brainstem and dive at an almost perpendicular angle into the tissue (Figures 4A-C, Supplemental Figure 3C). Arterioles are highly enriched in the RPa compared to surrounding regions of the brainstem (Figure 4A-C and Supplemental Figure 3C), suggesting a strong impact on blood perfusion of that part of the brain. To investigate the response of these vessels to CO_2_/H^+^, we generated living brain slices in a coronal orientation and examined the vascular reactivity of those penetrating arterioles to an acidic solution. As shown before for forebrain regions^29^, penetrating arterioles of the RPa dilate upon decreased pH (Figures 4D-F). Impaired cerebrovascular reactivity in this area would therefore lead to an accumulation of CO_2_. To investigate this, we developed a technique to induce recombination in endothelial cells in a specific brain region only. After 4-hydroxy-tamoxifen was injected into the brain of inducible *Cdh5*-CreER^T2^;Ai14^fl/+^ reporter mice, the recombination-induced expression of the fluorescent protein tdTomato was present only in endothelial cells surrounding the injection site (Figures 4G, H and Supplemental Figures 3D-G), compared to the panendothelial recombination with systemic injection of tamoxifen (Supplemental Figure 3H). By local injection, we induced recombination in 63.7±1.5% of the vasculature in the RPa (Figure 4G). Using this technique in mice expressing tdTomato and being deleted for the endothelial Gα_q/11_ pathway upon recombination, we successfully induced loss of cerebrovascular reactivity only in the RPa (Figure 4H). Strikingly, injecting 4-hydroxy-tamoxifen into the RPa of Cre-positive mice, thereby inducing the loss of Gα_q/11_ signaling in RPa endothelial cells, led to a stronger reduction of the iBAT temperature upon CO_2_ exposure than in Cre-negative mice (Figures 4I, J). Together, these results suggest an essential role of cerebrovascular reactivity in the removal of CO_2_ and maintenance of the acid-base balance in the RPa, thereby protecting the body from heat loss.

**Figure 4.**
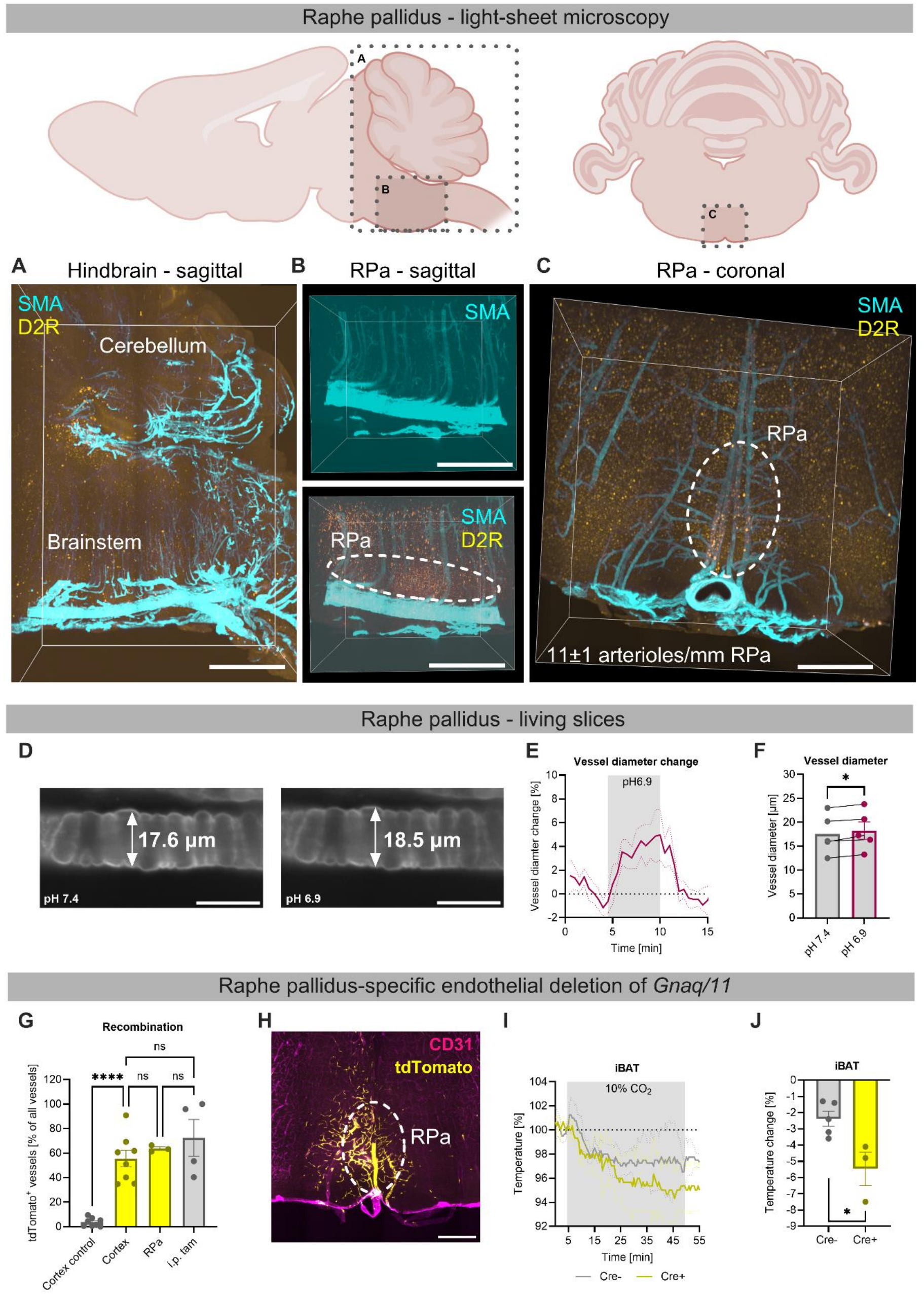
Impaired cerebrovascular reactivity in the raphe pallidus alters temperature regulation. (**A-C**) Light-sheet microscopy of cleared hindbrain tissue stained for alpha smooth muscle actin (SMA) and dopamine receptor 2 (D2R), and a scheme illustrating where the exemplary images are located. (A) Hindbrain in sagittal view. Scale bar, 500 µm. (B) Raphe pallidus (RPa), marked by a dotted circle, in sagittal view. Scale bar, 500 µm. (C) RPa, marked by a dotted circle, in coronal view. Scale bar, 500 µm. 11±1 penetrating arterioles were found per mm RPa (rostrocaudal orientation) (n=4 mice). (**D**) Representative images of lectin-coupled Alexa568-stained penetrating arterioles in acute brain slices of the raphe pallidus before (pH 7.4) and during stimulation (pH 6.9). Scale bars, 20 µm (**E**) Traces of diameter measurements before, during, and after the stimulation (n=5). (**F**) Change in arteriolar diameters (1 arteriole per animal, mean of 3 different sites of each vessel; n=5 mice per group). (**G**) Local induction of recombination using 4-hydroxy-tamoxifen (4-OHT) injections in the cortex and RPa compared to a cortex control region and an induction using intraperitoneally injected tamoxifen in Ai14.Cdh5-CreER^T2^ mice (n=3-8). (**H**) Representative image of locally induced tdTomato recombination (yellow) after 4-OHT injection, co-stained with the endothelial marker CD31 to confirm specificity and recombination efficacy. Scale bar, 400 µm. Overview images of that region are shown in Supplemental Figure 3D and E. (**I**) iBAT temperature during CO_2_ exposure in Ai14.Cdh5-CreER^T2^ x Gnaq^Fl/Fl^ x Gna11^-/-^ mice, either Cre+ or Cre-, which received an injection of 4-OHT in the RPa two weeks before measurement (n=3-5). (**J**) Percentage temperature change quantified from (I). Statistics: Paired t-test (F), Ordinary one-way ANOVA with Tukey’s multiple comparisons test (G), Unpaired t-test (J). Data are presented as mean ± S.E.M. * p<0.05, **** p<0.0001. Detailed information on the exact test statistics is provided in Supplemental Data Table 2.

### Impaired cerebrovascular reactivity affects peripheral energy metabolism

Cerebrovascular reactivity is not only relevant during exposure to CO_2_ or under pathological conditions such as sleep apnea or COPD, but is also active during physiological peaks of CO_2_ concentrations in everyday life, for example, during speaking in humans or sniffing in mice. We have shown previously that already short apneic periods of a few seconds can increase cortical blood flow^29^. In addition, perfusion peaks during baseline recordings strongly correlate with exhaled CO_2_ peaks in humans^48^, implicating a strong influence of even small changes in blood CO_2_ levels on brain perfusion. Therefore, we wondered whether an impaired cerebrovascular reactivity to CO_2_ could induce long-term adaptations due to central CO_2_ accumulation, and examined baseline parameters in Gα_q/11_^beKO^ mice. Indeed, we found a lower baseline pH in the brains (Figure 5A) and a reduced number of cFOS-positive cells in the RPa of Gα_q/11_^beKO^ mice (Figure 5B, C), suggesting a constant dysregulation of central thermoregulation and energy metabolism due to brain pH shifts. Although baseline body and iBAT temperatures were not different between genotypes (Figure 3D-G), we found an energy-saving phenotype in Gα_q/11_^beKO^ compared to control mice. This phenotype was reflected by reduced locomotion in a running wheel setup and at baseline in their home cage compared to control mice (Figure 5D, E) and an increased adipose tissue mass two to three weeks after tamoxifen treatment. Although body weight itself was not different, Gα_q/11_^beKO^ mice had a higher body fat content and lower lean mass compared to control mice (Figure 5F-H), which was driven by white adipose tissue depots (Figure 5I, J). Overall energy or water intake was not different between Gα_q/11_^beKO^ and control mice (Supplemental Figure 4A). Considering the reduced motility and the altered body composition, we wondered whether metabolic challenges lead to different responses in these mice. Interestingly, a high-fat diet for 12 weeks did not aggravate but conserved the metabolic phenotype. Gα_q/11_^beKO^ mice did not gain more weight but still had higher fat and decreased lean mass than control mice (Figures 5K-M). These body composition effects might be explained by a higher weight gain efficiency under normal and high-fat diet conditions in Gα_q/11_^beKO^ compared to control mice (Figure 5N). Surprisingly, energy expenditure or respiratory exchange ratios were not different between Gα_q/11_^beKO^ and control mice in both diet conditions (Supplemental Figures 4C, D). Although brain pH was reduced in Gα_q/11_^beKO^ mice (Figure 5A), blood gas levels were not different between the two genotypes (Supplemental Figures 4E-H), suggesting a brain-specific dysregulation of acid-base balance due to impaired cerebrovascular reactivity. A reduced blood pH after a high-fat diet (Supplemental Figure 4H) confirms findings in mice and humans^49,50^.

**Figure 5.**
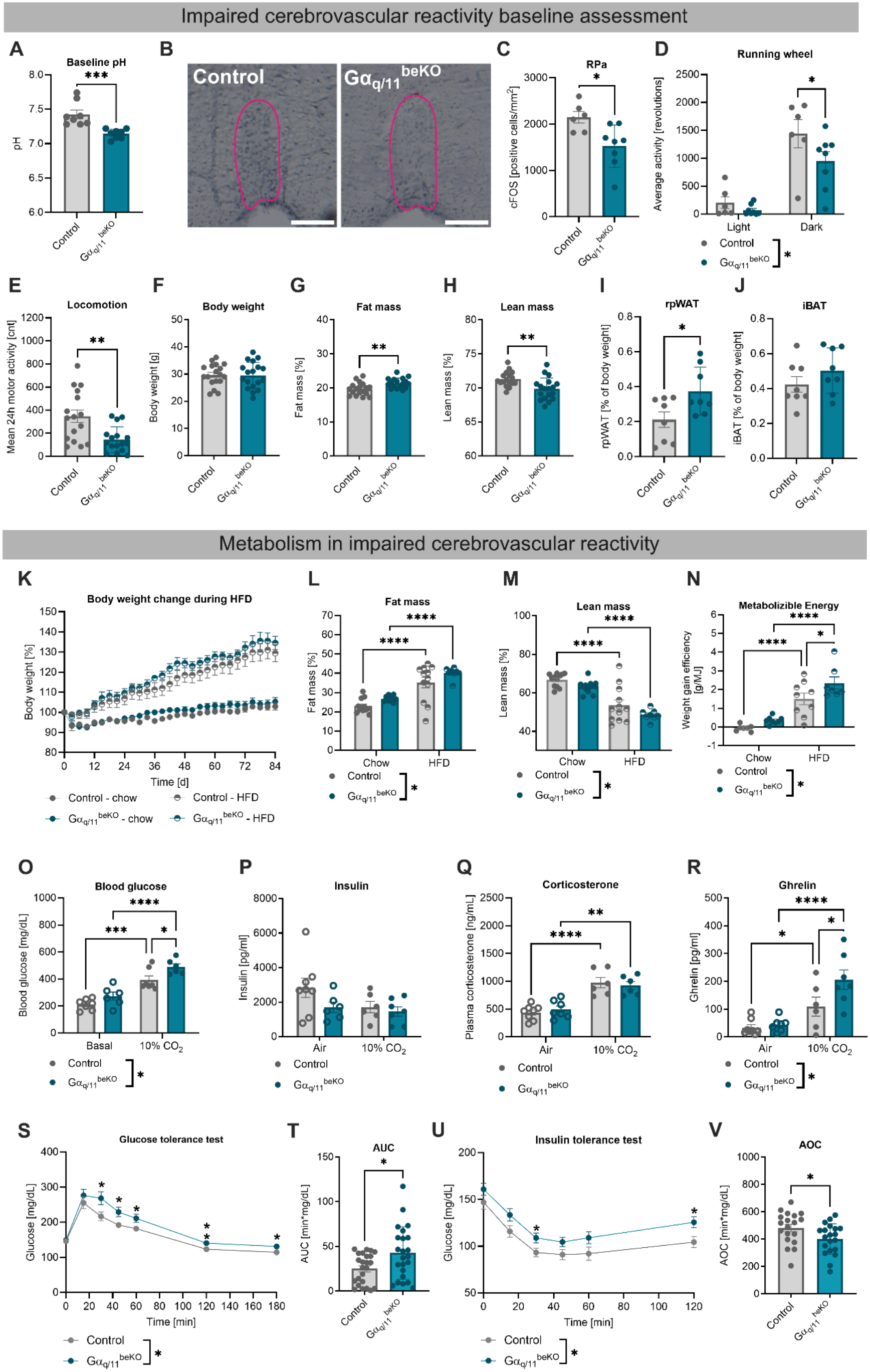
Impaired cerebrovascular reactivity affects peripheral energy metabolism. (**A**) Baseline pH levels in the brains of Gα_q/11_^beKO^ and control animals (n=8). (**B**) Exemplary images of DAB staining for cFOS in the raphe pallidus (RPa, marked purple) of Gα_q/11_^beKO^ and control animals. Scale bar, 200 µm. (**C**) Quantification of cFOS-positive cells of Gα_q/11_^beKO^ and control animals in the RPa (n=6-8). (**D**) Average activity measured in revolutions in the running wheel divided in dark and light phases of Gα_q/11_^beKO^ and control animals (n=6-8). (**E**) Mean homecage activity over 24 h of Gα_q/11_^beKO^ and control animals (n=16). (**F**) Body weight of Gα_q/11_^beKO^ and control animals (n=18). (**G**) Percentage fat mass of Gα_q/11_^beKO^ and control animals (n=17-18). (**H**) Percentage lean mass of Gα_q/11_^beKO^ and control animals (n=17-18). (**I**) Percentage of retroperitoneal white adipose tissue of total body weight of Gα_q/11_^beKO^ and control animals (n=8). (**J**) Percentage of iBAT of total body weight of Gα_q/11_^beKO^ and control animals (n=8). (**K**) Body weight change during a 12-week-high fat or chow diet (HFD, chow) in Gα_q/11_^beKO^ and control animals (n=9-12). (**L**) Percentage fat mass of Gα_q/11_^beKO^ and control animals after HFD or chow diet (CD) (n=8-12). (**M**) Percentage lean mass of Gα_q/11_^beKO^ and control animals after HFD or CD (n=8-12). (**N**) Metabolizable energy of Gα_q/11_^beKO^ and control animals after HFD or CD (n=7-9). (**O**) Levels of blood glucose basal and after a 45-minute CO2 exposure in Gα_q/11_^beKO^ and control animals (n=6-7). (**P**) Levels of insulin after a 45-minute air or CO2 exposure in Gα_q/11_^beKO^ and control animals (n=6-8). (**Q**) Levels of plasma corticosterone after a 45-minute air or CO2 exposure in Gα_q/11_^beKO^ and control animals (n=6-8). (**R**) Levels of ghrelin after a 45-minute air or CO2 exposure in Gα_q/11_^beKO^ and control animals (n=6-8). (**S**) Curves of the glucose tolerance test of Gα_q/11_^beKO^ and control animals and (**T**) the corresponding area under the curve (n=24). (**U**) Curves of the glucose tolerance test of Gα_q/11_^beKO^ and control animals and (**V**) the corresponding area over the curve (n=24). Statistics: Mann-Whitney test (A), unpaired t-test (C,E,F,G,H,I,J,T,V), 2-way ANOVA with uncorrected Fisher’s LSD (D,L,M,N,O,P,Q,R), 2-way RM ANOVA with Tukey’s multiple comparisons test (S,U). Data are presented as mean ± S.E.M. * p<0.05, ** p<0.01, *** p<0.001, **** p<0.0001. Detailed information on the exact test statistics is provided in Supplemental Data Table 2.

The loss of cerebrovascular reactivity in Gα_q/11_^beKO^ mice and chronic CO_2_ accumulation might induce other effects on energy metabolism. Indeed, CO_2_ also induces a rise in blood glucose levels, which were significantly higher in Gα_q/11_^beKO^ mice compared to control mice, without having effects on insulin levels (Figure 5O, P). To examine whether other factors that could affect energy metabolism are altered by CO_2_ or impaired cerebrovascular reactivity, we measured hormone levels in these mice after CO_2_ or air exposure. Interestingly, we again found corticosterone to be increased upon CO_2_ exposure but, except for ghrelin, no other hormone alterations due to CO_2_ or impaired cerebrovascular reactivity (Figure 5Q, R, Supplemental Figure 5A-J). The levels of ghrelin were not increased by CO_2_ exposure but were also higher in Gα_q/11_^beKO^ mice (Figure 5R), indicating an amplification of the CO_2_ effect by an accumulation of CO_2_ in the brain.

Since glucose levels were increased in CO_2_ exposure and ghrelin can also affect glucose metabolism, we wondered whether the response to glucose and insulin was altered in Gα_q/11_^beKO^ mice. To examine the glucose response machinery in these mice, we performed glucose and insulin tolerance tests (GTT and ITT, respectively). Interestingly, Gα_q/11_^beKO^ mice showed reduced glucose tolerance compared to control mice in the GTT (Figures 5S, T) and an overall higher glucose level and reduced insulin tolerance during the ITT (Figures 5U, V). Considering the larger increase in blood glucose during CO_2_ exposure in Gα_q/11_^beKO^ mice and the central regulation of glucose tolerance mechanisms^51^, these findings suggest an effect of CO_2_ accumulation in the brain on glucose levels and resistance development. Therefore, we can show that a dysfunctional cerebrovascular reactivity to CO_2_ is strongly linked to impaired peripheral energy metabolism.

## Discussion

CO_2_ is generated by each active cell during energy metabolism. Here, we show that this byproduct controls body temperature by suppressing heat generation in thermogenic fat tissue, and this regulation is strongly affected by endothelium-controlled perfusion in the brain. We propose that CO_2_ which is generated by energy metabolism shuts down facultative heat generation by BAT and serves as a mediator of direct negative feedback of high metabolism. Mechanistically, the acute temperature response to CO_2_ is driven by the acidification of the brainstem area RPa and mediated via inactivation of D2R-expressing neurons in that region. During these processes, cerebrovascular reactivity acts as a critical modifier that drives pH normalization under acute CO_2_ exposure and controls local CO_2_ levels by vessel dilation. Gα_q/11_ signalling in endothelial cells is essential for the perfusion increase upon CO_2_, and its impairment amplifies brain acidification and iBAT inhibition. While the acute response relies on local RPa circuits, chronic loss of cerebrovascular reactivity to CO_2_ leads to persistent acidification and RPa inhibition, driving a systemic energy-saving phenotype characterized by increased fat deposition, reduced locomotor activity, and impaired glucose tolerance.

The RPa is well known to have several effects on peripheral energy metabolism, including iBAT activity^2,52^. Whereas TRH+ neurons in that region do not affect thermogenesis^53^, serotonergic and D2R^+^ neurons in the RPa drive iBAT activity and body temperature maintenance via sympathetic innervation^39,54,55^. The RPa itself is regulated by several brain regions involved in energy metabolism including projections from warm-sensitive neurons in the dorsal raphe nucleus that lead to a reduction in iBAT and motor activity^52^. In this study, we show that CO_2_ inactivates D2R^+^ neurons and iBAT activity via local pH decrease in the RPa. Those neurons have been shown to be inhibited by dopamine released by neurons of the posterior hypothalamus^39^, and the D2R in the RPa might explain the body temperature-reducing activity of dopamine receptor agonists, too^56^. There are two subpopulations of D2R+ neurons in the RPA, serotonergic and non-serotonergic^39^. Since we do not see a reduced activity of serotonergic neurons in the RPa, we assume that the affected population of neurons is D2R-positive but does not belong to the serotonergic cell population. However, although we identified this subpopulation of neurons in the RPa to be responsive to CO_2_, the involvement of dopamine from other brain regions in the CO_2_ response is rather unlikely since we observed an effect of shifting the pH locally in the RPa on iBAT thermogenesis. This finding implicates direct inhibition of D2R^+^ neurons by an increased concentration of protons. Several ion channel-mediated effects are described to mediate hyperpolarization of neurons by a pH drop, including the activation of chloride channels^57^ and potassium channels^58^, or the inactivation of glutamate receptors^59^. In addition, intracellular mechanisms such as the inhibition of the Na^+^-K^+^-ATPase^60^ or glycolysis via inhibition of phosphofructokinase 1^61^ might also play a role in the inactivation of D2R+ neurons in the RPa by CO_2_. The RPa both regulates and senses temperature changes in the body^19^, making this region one of the main hubs of integrating and regulating peripheral temperature signals. Although we found the strongest reduction of cFOS expression in the RPa, we cannot exclude effects of CO_2_ on other thermoregulatory nuclei such as the preoptic area.

The effect of the RPa acidification on iBAT activity occurs within minutes, which suggests rather a synaptic connection than an alteration of hormone levels leading to iBAT modification. D2R-expressing neurons in the RPa project downstream to sympathetic premotor neurons in the spinal cord controlling BAT innervation and thereby drive baseline thermogenesis^39^. However, we found an increase in corticosterone and ghrelin blood levels upon CO_2_ exposure. Although both hormones are described as being involved in body temperature and iBAT regulation^36,62^, we did not observe the characteristic downstream effects of these hormones, such as UCP1 regulation^63^ or vasodilation in the tail^62^ upon CO_2_ stimulation. Corticosterone is released in stressful conditions, and CO_2_ induces anxiety-like behavior by activating neurons in the amygdala^12^ and leads to activation of the HPA axis^64^. Ghrelin, on the other hand, might be part of a compensatory neuroendocrine response to restore energy homeostasis under suppressed heat production^65^. Since CO_2_ was shown to activate the sympathetic nervous system^66^, the downregulation of the iBAT activity by CO_2_ was unexpected but highlights the importance of region-specific effects of CO_2_ in the brain^67^. Therefore, increased CO_2_ accumulation in the brain may influence peripheral metabolism through the sympathetic nervous system, which extensively innervates both WAT and BAT. Since norepinephrine affects glucose uptake in adipose tissue^68^, these effects may also explain changes in glucose and insulin tolerance.

CO_2_ is a byproduct of ATP generation during the Krebs cycle and the respiratory chain and, therefore, one of the molecules strongly released by active cells such as neurons or muscle cells. It is well described that hypercapnia, the increased partial pressure of CO_2_ in the blood, occurs during respiratory diseases and limits exercise capacity^69,70^. Here, we show that increased CO_2_ not only reduces motor activity but also energy consumption by temperature maintenance, suggesting a negative feedback control. Indeed, a locally impaired removal of CO_2_ in the brain by a lack of perfusion increase was sufficient to amplify iBAT inhibition. In addition, chronically impaired cerebrovascular reactivity, modelled by deletion of the Gα_q/11_ signalling pathway in brain endothelial cells, led to reduced motor activity and increased fat storage, suggesting an energy-saving phenotype and highlighting the role of a functionally stable endothelium in the brain. Interestingly, baseline pH was already decreased in the brains of Gα_q/11_^beKO^ mice, supporting the importance of acute and even small perfusion changes in altering CO_2_ levels in the brain, changes that are sufficient to affect cerebral blood flow and neuronal rhythmicity^48,71^. In addition, acute exposure to a low CO_2_ concentration was shown to reduce brain metabolism and functional connectivity in humans^72^.

Hypercapnia occurs chronically in patients with severe COPD or obesity hypoventilation syndrome^70,73^. Both conditions are strongly associated with signs of an energy-saving phenotype, such as muscle loss, reduced activity, and changes in body composition^74,75^. Our findings offer a novel explanation for how the central accumulation of CO_2_ and subsequent acidification in the brain could lead to altered body temperature regulation and changed metabolism in these patients. Interestingly, the rare but severe congenital hypoventilation syndrome goes along with temperature decrease and circadian dysregulation^76^, indicating a stronger effect on body temperature with severe hypoventilation and subsequent hypercapnia. An energy-saving phenotype occurs also physiologically in mammals undergoing hibernation and can be induced in mice as well^77^. The rising CO_2_ levels during hibernation^78^ might be part of the hypothermia-inducing processes leading to a torpor-like state.

We show that the loss of Gα_q/11_ signaling in the endothelium of the RPa affects the thermogenesis response to CO_2_. In previous studies, we already identified the pathway by which a pH shift activates the endothelial proton receptor GPR4^29^, leading to nitric oxide and prostaglandin release and subsequent vasodilation. By revealing that a lack of perfusion response causes an aggravated pH drop in the brain tissue, we provide an explanation for stronger effects of CO_2_ on neurons regulating behavior and metabolism in Gα_q/11_^beKO^ mice. This finding highlights the importance of a functionally intact neurovasculature for the activity of neighboring neurons. Since cerebral endothelial dysfunction is a common phenomenon in metabolic diseases, the accompanying lack of perfusion increase to CO_2_ might add to the worsening of the underlying disease and peripheral metabolism.

Rising ambient CO_2_ levels and extreme heatwaves present dual challenges. While atmospheric CO_2_ increases are not expected to result in physiological effects we used in our study, occupational environment accumulation in poorly ventilated spaces combined with impaired vascular reactivity in vulnerable populations could exacerbate temperature adaptation failures. In that regard, the brain blood vessels work as a cooling system, transporting a cooling liquid, the blood, through the brain, and CO_2_ would act as a mediator to mitigate overheating of the brain, which is already warmer at baseline in humans^5^. Interestingly, increased CO_2_ can also affect cognitive function in humans^79^, and might be even more harmful in people who cannot remove the CO_2_ due to an impairment of cerebrovascular activity.

Altogether, we show that CO_2_ affects temperature regulation via acidification of the RPa and subsequent inhibition of iBAT activity. Together with the downregulation of motor activity, CO_2_ mediates a direct negative feedback control of energy metabolism. This effect is aggravated by endothelial dysfunction and chronically leads to changes in activity, body composition, and glucose metabolism. Our data suggest that the brain vasculature is a critical regulator of cerebral and peripheral metabolism and its dysfunction in metabolic diseases worsens the underlying pathologies.

## Star Methods

### Animals and induction of recombination

All mouse lines of this study were established on a C57/Bl6 background. We used littermate mice balanced for age and sex between experimental groups. Age and sex were considered as part of the group allocation process. Mice of both sexes were used. We used mice between 2 and 13 months of age. The mice were kept at a constant temperature and humidity (22 °C and 50%, respectively) on a 12-hour light/ dark cycle and were provided with standard laboratory chow and water *ad libitum*. Brain endothelial-specific knockout (beKO) animals were generated by using the bacterial artificial chromosome (BAC)-transgenic *Slco1c1*-CreER^T2^ strain^80^, which expresses the tamoxifen-inducible CreER^T2^ recombinase under the control of the mouse *Slco1c1* regulatory sequences in brain endothelial cells The Cre mice were crossed with mice carrying a floxed Gα_q_ allele (*Gnaq*^fl/fl^), and they were Gα_11_-deficient (*Gna11*^-/-^)^81^ (*Gnaq*^fl/fl^; *Gna11*^-/-^), leading to a deletion of the Gα_q/11_ pathway in brain endothelial cells (Gα_q/11_^beKO^) after treatment with tamoxifen (1 mg tamoxifen (Sigma-Aldrich) per 20 g body weight, dissolved in 90% miglyol® 812 /10% ethanol i.p. every 12 h for 5 consecutive days). Littermates lacking the Cre transgene and heterozygous for the expression of Gα_11_ (*Gnaq*^fl/fl^; *Gna11*^-/+^) were used as controls and received tamoxifen in parallel with the knockout animals.

For the brain region-specific deletion of Gα_q/11_ in endothelial cells, animals were generated by crossing the bacterial artificial chromosome (BAC)-transgenic *Cdh5*-CreER^T2^ strain^82^ with the above-mentioned Gα_q_-floxed and the Gα_11_-deficient mice. To assess endothelial recombination in the *Cdh5*-CreER^T2^ strain, we used the Ai14^+/fl^ reporter mouse, leading to tdTomato expression upon systemic tamoxifen or local 4-hydroxytamoxifen treatment^83^ (see stereotaxic injections below). We waited at least 15 days after induction of recombination before performing experiments.

All animal experiments were approved by the local animal ethics committees (Regierungspräsidium Karlsruhe; Ministerium für Landwirtschaft, Umwelt und ländliche Räume, Kiel, Germany). The investigators were blinded to the genotype of the mice in all experiments and analyses.

### Stereotaxic injections to induce local recombination

For local recombination, mice were anesthetized with ketamine (65 μg/g body weight, i.p.) and xylazine (14 μg/g body weight, i.p.) plus carprofen (5 µg/g body weight, s.c.) before they were fixed in the stereotaxic frame (David Kopf Instruments). Lidocaine (1%, s.c.) was used as a local anesthetic in the skin above the skull. During the procedure, the body temperature of the animals was maintained at 37 °C using a heating plate. The following coordinates relative to the bregma were used to inject into the RPa: ML (X): ±0 mm, DV (Z): −5.7 mm, and three different sites AP(Y): -5.3 mm, -5.5 mm, -5.7 mm. The three injections of 4-hydroxytamoxifen (H7904, Merck, 12 mg/ml in 60% ethanol, 3 x 33.3 nl) were performed at a rate of 40 nl/min using a microinjector (Nanoliter2020, WPI), and the capillary stayed in place for another 10 min to avoid backflow. The scalp was sutured, and the animals were returned to their home cage. They were treated with carprofen (5 µg/g body weight, s.c.) for 2 days after surgery.

### Thermography and acute hypercapnia in conscious mice

The animals were shaved in the iBAT area with a trimmer under isoflurane (4%) two days before the measurement. On the day of the experiment, animals were single-housed 2-3 h before starting the experiment. Cages were ventilated with gas at a flow rate of 1l/min. The flow regulator was set as follows for a treatment with 10% CO_2_: 100 ml/min CO_2_, 210 ml/min O_2,_ and 690 ml/min N_2_. For the control group, the amount of N_2_ was set to 790 ml/min, 210 ml/min O_2,_ and no CO_2_ was added. During the duration of the experiment, the animals were recorded, and thermographic images were taken using the infrared camera (VarioCam® HiRes 640, InfraTec GmbH Infrarotsensorik und Messtechnik). Images were recorded at a frequency of 1 image/sec. The analysis was performed using the IRBIS®3 software. Regions of interest were placed over the iBAT, the eyes, or the tail of the animals.

### Thermography and acute hypercapnia in anesthetized mice

To test the effect of CO_2_ under anesthesia, mice were anesthetized using either pentobarbital (75 μg/g body weight), ketamine (65 μg/g body weight, i.p.) and xylazine (14 μg/g body weight, i.p.), or 2,2,2-tribromoethanol (TBE = Avertin®, 426.5 μg/g body weight, i.p.). The animals were shaved in the iBAT and back area with a trimmer. The animal was placed on a water-based heating plate (33 °C), a tracheotomy was performed, and a small ventilatory tube connected to a small animal ventilation system (MiniVent, 845, Harvard Apparatus) was inserted into the trachea as described before^29^. Ventilation volume (225 μl) was constant, and ventilation frequency was adapted to a physiological expiratory CO_2_ concentration of 35-45 mmHg that was continuously controlled with a capnometer (microCapstar, CWE Inc.). Ventilation frequency typically ranged between 120 and 150 breaths per minute. For hypercapnic challenge, the gas mixture was changed from 79% N_2_ and 21% O_2_ to 69% N_2_, 21% O_2,_ and 10% CO_2_. Animals were treated for 30 min before the mixture was switched back to previous settings, and recovery was recorded until the animal reached baseline values, but for at least 30 min. For stimulation by endogenous CO_2_, mice were hypoventilated with the minimal ventilation frequency that could be set by the ventilation device (75 breaths per minute) for 10 min. Bicarbonate treatment was performed by injecting 2 mmol/g body weight i.p. 15 min before stimulation with CO_2_ as described by others^12,84^. During the duration of the experiment, the animals were recorded, and thermographic images were taken using the infrared camera (VarioCam® HiRes 640, InfraTec GmbH Infrarotsensorik und Messtechnik). Images were recorded at a frequency of 1 image/sec. The analysis was performed using the IRBIS®3 software. Regions of interest were placed over the iBAT, the back of the animal (reference), the tail of the animal, and the bedding of the cage. Body temperature recordings were performed using an intrarectal probe (Rectal TKM-0902, Föhr Medical Instruments).

### Local proton shift in the raphe pallidus

To mimic a local effect of CO_2_ in the brain, an acidic solution (aCSF, pH 3) was injected into the RPa. Animals were anesthetized and ventilated as described above (acute hypercapnia in anesthesia). A glass capillary containing acidic aCSF (pH 3) or a control solution (pH 7.4) was inserted into the desired position in the brain (Cortex: X: ±1.0, Y: ±1.0-2.0, Z: -0.8; RPa: X (ML): ±0.0, Y (AP): -5.6, Z (DV): -5.7). The total injected volume was 200 nl in the cortex and 100 nl in the RPa. The aCSF was labelled with FITC-Dextran 500 or 2000 kDa (1mg/ml, TdB Consultancy AB). Injection sites were checked by labelling nuclei using 4’,6-diamidino-2-phenylindole (DAPI, Thermo Fisher Scientific) and assessing FITC fluorescence using a fluorescence microscope (Leica DMI 6000B, Leica Microsystems AG).

### Measurement of pH and cerebral blood flow in the brain

Recordings of pH and cerebral blood flow were performed as described previously^85^. Briefly, mice were anesthetized with 1.5-2% isoflurane in N_2_:O_2_ (3:2) and were allowed to breathe spontaneously through a head mask. Body temperature was maintained at 37 °C with a servo-controlled heating pad. The animal was fixed in a stereotaxic frame, and a craniotomy was performed in the right parietal bone using a drill. The dura in the cranial window was carefully dissected, and the tissue was kept wet with aCSF (pH 7.4). In order to measure changes in blood flow simultaneously with changes in pH, a laser Doppler needle probe (Laser-Doppler 403 connected to a PeriFlux5000, Perimed AB) was positioned adjacent to the intracortical microelectrode. The laser Doppler flow (LDF) signal was digitized and displayed together with the pH signals. Ion-sensitive microelectrodes were prepared according to Voipio and Kaila^86^. In each experiment, an H^+^-sensitive microelectrode was lowered into the cortex together with another microelectrode (outer tip diameter = 20 µm) filled with 150 mM NaCl and 1 mM HEPES to serve as a reference. An Ag/AgCl reference electrode was implanted under the skin of the animal’s neck. The voltage signal recorded by the reference electrode was subtracted from that of the pH-sensitive microelectrode by dedicated differential amplifiers and associated filter modules (NL106 and NL125; NeuroLog System; Digitimer). The resulting signal was digitized and continuously acquired at a sampling frequency of 500 Hz with a dedicated analog-to-digital (A/D) converter (NI USB-6008/6009) controlled through a custom-made program in LabVIEW (2019 SP1, National Instruments). The complete surgery and preparation were carried out in an enclosed Faraday cage. For the cerebral blood flow recordings using LDF, a biological zero value was obtained after terminating each experiment as a reference point. After a 15-min baseline acquisition, 3 min hypercapnia was induced by CO_2_-enriched gas inhalation (10% CO_2_, 21% O_2_ in N_2_).

### Retrograde tracing

Retrograde tracing was performed as described previously^53^. Animals were first anesthetized using ketamine (65 μg/g body weight; i.p.) and xylazine (14 μg/g body weight; i.p.). The area of the iBAT was shaved and a skin incision was made. The tissue was carefully parted to reveal the iBAT pads on both sides. Pseudorabies GFP-tagged virus (Bartha strain) was loaded into a Hamilton syringe and 5 µl was delivered into each iBAT pad. The skin was then closed using vicryl suturing material. Animals were treated with carprofen (5 mg/kg body weight; s.c.) post-surgery. Animals were sacrificed 5 days after surgery.

### Telemetric measurement of body temperature and motor activity

Thirty min prior to the surgery, animals received a carprofen injection (s.c., 5 mg/kg, 5 μl/g body weight). The peritoneum was opened with a small incision of approximately 1 cm before the sterilized probe was implanted (TA-F10, Data Science International). During the whole procedure, the tissue was kept wet using 0.9% sodium chloride. The peritoneum was then closed using a resorbable thread (Ethicon, Coated Vicryl, 6-0, V302), whereas the skin was closed with a non-resorbable thread (Resopren, 5-0, REF 770713). The animals were given a period of fourteen days before further experiments. For the measurements, the PhysioTel system of Data Science International (DSI, Receiver RPC-1, PhysioTel Data Exchange Matrix; Software: Dataquest A.R.T.™ 4.3) was used. Mice were measured in parallel to assess basal body temperature and activity. Body temperature and motor activity were measured every 2 minutes. For measurements under acute hypercapnia, data were gathered every 10 seconds.

### Indirect calorimetric measurements

The animals were placed in individual cages one week before the start of the experiment. For indirect calorimetry, mice were kept in a ventilated 8-cage calorimetry system (PhenoMaster, TSE Systems) for 6-7 days on a 12-hour light (6:00-18:00 h) / dark cycle at room temperature. Food and water intake and activity detection through infrared motion sensor were constantly monitored. O_2_ and CO_2_ concentrations in the cages were measured every 30 min to determine O_2_ consumption, CO_2_ production, energy expenditure, and the respiratory exchange ratio (RER). The reported energy expenditure refers to the lean mass with the exponential factor of 0.75. The first 48 h of the measurement had been excluded for reasons of the habituation of the animals to the calorimetric system. Therefore, the shown data are an average of 4 days per animal from days 3 to 6 of the calorimetric measurement.

### High-fat diet exposure

Mice were fed either a control diet (sniff® E15745-04, 10% fat, 20% protein, 70% carbohydrates) or a high-fat diet (sniff® E15742-347, 60% fat, 19% protein, 21% carbohydrates) for a period of 12 weeks.

### Glucose tolerance test (GTT)

Mice received a cage change and were deprived of food for 6 h during their light phase. Blood glucose was measured prior to injection of glucose (t = 0 min) and 15, 30, 45, 60, 120, 180 min after injection using Accu-Chek® Performa glucose sensor with Accu-Chek® Inform II strips. Mice received an i.p. injection of 2 g glucose/kg body weight with an injection volume of 10 μl/g body weight and blood was collected from the tail at the indicated time points.

### Insulin tolerance test (ITT)

Mice received a cage change and were deprived of food for 6 h during their light phase. Blood glucose was measured prior to injection of glucose (t = 0 min) and 15, 30, 45, 60, 120 min after injection using an Accu-Chek® Performa glucose sensor with Accu-Chek® Inform II strips. Mice received an insulin i.p. injection of 1 U/kg body weight in an injection volume of 10 μl/g body weight and blood was collected from the tail at the indicated time points. Glucose (2 g/kg body weight in an injection volume of 10 μl/g body weight) was injected if the blood sugar level was lower than 35 to 40 mg/dl and mice showed signs of acute hypoglycemia.

### Voluntary exercise

To test the voluntary activity, mice were located to running wheel cages with a free-hanging running wheel. Running-wheel usage of single-housed mice was recorded and analyzed using the ClockLab system and software (6.0.34, Actimetrics, Evanston, USA). Activity was recorded for two weeks to calculate the daily average.

### Body composition

Prior to the measurement, the body weight was recorded. The body composition was measured using the Bruker Minispec LF110 body composition analyzer time-domain nuclear resonance (TD-NMR) system. Recorded parameters included lean mass, fat mass, and free body fluid. Values were normalized to the body weight.

### Blood gas analysis

Venous blood from the facial vein was collected from awake mice in heparinized capillary tubes and immediately analyzed with a blood gas analyzer (GEM Premier 4000, Werfen) for pH, pCO_2_, and pO_2_. A quality control check was done. Bicarbonate (HCO_3_^-^) was calculated according to the Henderson-Hasselbalch equation.

### Measurements of adipokines and metabolic markers in plasma samples

Blood samples were obtained from the left ventricle and collected into EDTA-coated tubes before perfusion. Samples were kept on ice until centrifugation (16400 x *g*, 4 °C, 5 min). All plasma samples were transferred into fresh tubes and stored at -80 °C until assays were performed. The MILLIPLEX® MAP MOUSE ADIPOKINE Metabolic hormone expended MAGNETIC BEAD PANEL 96-Well Plate Assay (Millipore; MADKMAG-71K and MMHMAG 44K) was used for the measurement (Luminex system, Millipore) according to the manual. Assays for plasma corticosterone (Drg Instruments), total triiodothyronine (T3, Gold standard diagnostic, NovaTec Immundiagnostica, DNOV053) and total thyroxine (T4, Drg Instruments G EIA-1781) were measured using the plate reader ClarioStar BMG Labtech.

### Arteriolar reactivity in acute brain slices of the RPa

Vascular reactivity was measured as described previously^29^. Briefly, coronal sections (300-350 µm) were prepared using a vibratome (Leica Microsystems, VT1000 S) in carbogen-gassed (5% CO_2_, 95% O_2_), cold, artificial cerebral spinal fluid (aCSF; NaCl 130 mM, KCl 3 mM, NaHCO_3_ 26.5 mM, MgCl_2_ 2 mM, NaH_2_PO_4_ 1.25 mM, ascorbic acid 0.4 mM, CaCl_2_ 2 mM, and D-glucose 10 mM). After slicing, tissue was stained for vessels with 2 µg/ml isolectin GS-IB4 conjugated to Alexa Fluor 568 (Thermo Fisher Scientific) at 37 °C in gassed aCSF for 45 min. Imaging was performed using a high-speed calcium imaging setup (FEI GmbH, Zeiss Axio Examiner D1). Slices were placed in a flow chamber that was perfused with aCSF containing U46619 (125 nM, Tocris), gassed with carbogen, set to a pH of 7.4, with a flow rate of 2 ml/min. For stimulation, the perfusate was switched to carbogen-gassed aCSF equilibrated to pH 6.9-7.0 for 5 min. Single arterioles were identified in brain slices in the RPa by typical ring-like labeling and a diameter >10 µm. Only vessels showing spontaneous movement were considered functional and included in the analysis. Vascular reactivity was analyzed using FIJI (www.fiji.sc/Fiji). To measure the change in vessel diameter over time, the fluorescence intensity profile was plotted throughout the whole imaging sequence, and the distance between the fluorescence intensity peaks was determined by using a macro (https://github.com/omsai/blood-vessel-diameter) as a measure of vessel diameter.

### Immunohistochemistry

After perfusion with 4% PFA, brains were post-fixed for 12 h. PFA-fixed brain sections were used, which were prepared either at a vibratome (Vibratome VT 1000S, VT 1200S, Leica Microsystems AG) or a cryotome (CM3050, Leica Biosystems GmbH) with a thickness of 50 or 35 µm, respectively. Stainings were performed in a 24-well plate. Generally, washing steps were performed in PBS for 10 min at room temperature. Before performing the staining, sections were washed with PBS three times. Afterwards, PBS was exchanged with blocking solution (3% BSA in 0.3% Triton-X-100 in PBS). After blocking for one hour at room temperature, sections were incubated with primary antibodies (Supplemental Table 1) in the blocking solution at 4 °C overnight. Subsequently, the sections were washed with PBS three times and incubated with secondary antibodies (Supplemental Table 1) in blocking solution at room temperature for three hours. Simultaneously, nuclei were stained with DAPI (Thermo Fisher Scientific, 1:2000). After three more washing steps, sections were mounted on SUPERFROST slides (Epredia) and sealed with coverslips by Dako fluorescent mounting medium (Agilent Dako). After drying, slides were stored light-protected at 4 °C.

### Confocal microscopy

Immunostaining images were taken by Leica TCS SP5 or Stellaris 5 DMI8 confocal laser scanning microscopes, and the LAS AF software was used for the appropriate imaging settings. Images were taken as z-stacks with 16-bit color depth or tile scans. Optimal z-stack step sizes were automatically calculated by the LAS AF software according to the optical characteristics of the objective, emission wavelength, and pinhole. Laser intensity and gain settings were adjusted to optimize the pixel saturation of the target structure.

### DAB-staining for cFOS

Sections from PFA-fixed tissue obtained at the vibratome with a thickness of 50 μm were used. After washing three times, 10 min each in PBS, antigen retrieval was performed for 30 min at 85°C (10 mM sodium azide, pH 6). After cooling down to room temperature, slides were washed and incubated for 30 min in 1% H_2_O_2_. This step was followed by washing three times and subsequent blocking for 1 h at room temperature (10% BSA, PBS Triton-X 0.2%). Thereafter, slides were incubated overnight at 4 °C with the primary anti-cFOS antibody (Supplemental Table 1). In the following, the slides were incubated for 1 h at room temperature according to the manufacturer’s instructions (VECTASTAIN® ABC Kit, Vector Laboratories). After washing, the slides were developed (peroxidase reaction) according to the vendor’s instructions (DAB peroxidase substrate, Vector Laboratories; nickel was used). After sufficient incubation (monitored under the microscope), the slides were washed again for 10 min. For dehydration, slides were treated in an increasing ethanol series followed by xylol incubation: 70% (1 min), 96% (3 min), 100% (3 min, twice), Xylol (5 min, twice). After mounting with DPX mounting medium (Sigma Aldrich) and drying overnight, slides were imaged and analyzed.

### Tissue clearing

Tissue preparation, staining, and clearing were performed according to a published protocol^87^ and as described previously^47^. The method is based on the iDISCO procedure but has been optimized to visualize the cerebral vascular system. After extraction, the tissue was postfixed at room temperature for 3 h in 4% paraformaldehyde. Dehydration was performed using ascending methanol concentrations and an incubation in 100% methanol for 2 h at room temperature. Lipids were extracted by incubating in dichloromethane:methane (2:1) overnight at room temperature, and samples were bleached using 5% H_2_O_2_ in methanol overnight at 4 °C. Afterwards, for rehydration, brains were incubated in descending methanol concentrations, and samples were kept at 37 °C in PBS 0.01% sodium azide for 24 h. Samples were blocked using porcine gelatin (0.2%) in PBS Triton X-100 (0.2%) for 24 h at 37 °C. Primary antibodies were incubated for 10 days at 37 °C in blocking solution. After washing overnight, secondary antibodies were incubated for 7 days at 37 °C. After the staining, clearing was started with dehydration and washing in a dichloromethane/methanol mixture as described above. Optically, the brains were cleared using benzyl and then transferred to ethyl cinnamate (ECi) for storage and imaging at room temperature.

### Light-sheet microscopy

After clearing, the mouse half brain was cut with a razor blade around the hindbrain. It was then trimmed into a smaller block that retained the cerebellum and brainstem, making the sample easier to handle and improving light penetration (Supplemental Fig. 6). The trimmed block (about 6.2 × 6.1 × 3.7 mm) was mounted in a chemically resistant, 3D-printed clamp. It was imaged in ECi (refractive index 1.56) on a home-built isotropic light-sheet microscope for cleared tissue^47^. A volume of about 4.1 × 4.7 × 5.1 mm was acquired as a tiled scan of 6 × 7 tiles (42 in total). Each tile measured 2048 × 2048 pixels (780 × 780 µm; pixel size 0.38 µm), and neighboring tiles overlapped by 15%. Each channel was recorded through a depth of 5.14 mm. The tiles were registered and stitched in BigStitcher^88^ and were visualized in Imaris.

### Determination of expression levels in brown adipose tissue

Reverse transcriptase quantitative PCR was used for the determination of the mRNA expression of *Ucp1, Dio2*, and *Adrb3* in the iBAT. We used the following primers: *Ucp1:* forward: 5´-CGACTCAGTCCAAGAGTACTTCTCTTC-3´, reverse: 5´-CCGGCTGAGATCTTGTTTC-3´, *Dio2:* forward: 5´-TCCTAGATGCCTACAAACAGGTTA-3´, reverse: 5´-CGGTCTTCTCCGAGGCATAA-3´, *Adrb3:* forward: 5´-GCCTTCAACCCGGTCATCTA-3´, reverse: 5´-CCATCAAACCTGTTGAGCGGT-3´. Quantification of gene expression was performed using the Ct value, which reflects the number of cycles at which the SYBR-emitted fluorescent signal of the amplification products crosses the threshold. The fold change in gene expression was calculated using the 2^-ΔΔCT^ formula. The protein amount of UCP1 in iBAT tissue was determined using Western blotting as described before^53^.

### Statistical analysis

All the values are expressed as means ± SEM. Analyses and their representation were performed using GraphPad Prism 10.4. Data values were assessed for normality by the Shapiro-Wilk or the Anderson-Darling test, for equal variances using the F test, and for homoscedasticity by Spearman’s test. If the raw data did not meet these criteria, a non-parametric method was applied. Two groups were compared using a two-tailed Student’s t-test or Mann-Whitney test. For multiple comparisons, we used ANOVAs, a Mixed-effects model (REML), or Kruskal-Wallis tests if the data set was not suited for ANOVA analyses. Tukey’s multiple comparisons or Fisher´s LSD test was performed if the main test showed a significant difference. Repeated-measures ANOVA and paired comparisons were applied, if suitable. Differences were considered to be significant at p < 0.05. Statistical details are listed in Supplemental Table 2.

## Lead contact

Further information and requests for resources and reagents should be directed to and will be fulfilled by the lead contact, Jan Wenzel.

## Materials availability

This study did not generate new unique reagents.

## Data availability

The data that support the findings of this study are available from the corresponding author upon reasonable request.

## Acknowledgments

The authors would like to thank Ines Stölting, Sonja Binder, and Frauke Spiecker (Institute of Experimental and Clinical Pharmacology and Toxicology, University of Lübeck) for their expert technical assistance. We thank Stefan Offermanns, Max Planck Institute for Heart and Lung Research, Bad Nauheim, Germany, for providing *Gna11*^-/-^ and *Gnaq*^fl/fl^ mice. The research leading to these results received funding from the Deutsche Forschungsgemeinschaft (GRK1957 to H.O., J.M., M.S., H.M.-F. and J.W., WE6456/1-1 to J.W.), the European Research Council (Synergy grant no. 2019-WATCH-810331 to R.N., V.P., and M.S.) and the Marie Sklodowska-Curie European Union’s Horizon 2020 research and innovation program (no. 813294 (ENTRAIN) to M.S. and J.W.). Graphical abstract and insets were created with BioRender.com.

## Author contribution

D.Z., M.R., T.M., N.F., L.K., A.M., R.D., A.-L.C., I.H., M.A., B.L., A-S.G., A.C., R.Ö., H.M.-F., and J.W. conducted experiments and analysed experimental data. J.H., N.W., V.P., R.N., H.B., H.O., R.Ö., J.M., E.F., and M.S. provided essential resources. R.N., V.P., H.B., H.O., R.Ö., J.M., and E.F. helped with data analysis and discussion. D.Z., M.R., M.S., and J.W. designed the research. J.W. supervised the project. D.Z. and J.W. wrote the manuscript, with editing and review by all authors. All authors read and approved the final version of the manuscript.

## Declaration of interests

The authors declare no competing interests.

## Figures and Legends

**Supplemental Figure 1.**
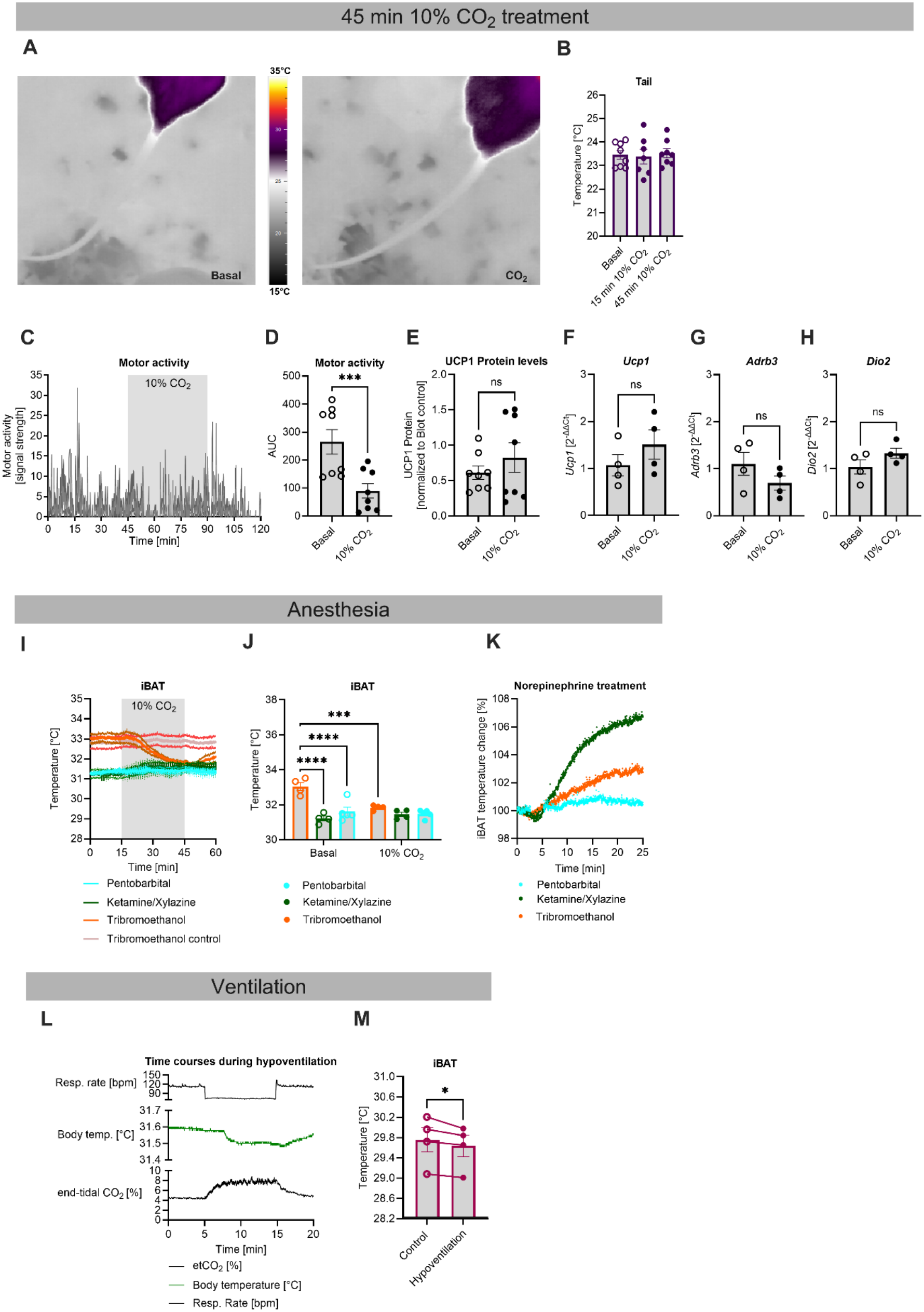
(**A**) Exemplary images of infrared thermography of the tail before and during a 45-min CO2 exposure. (**B**) Tail temperature before, after 15 min, and after 45 min CO2 (n=8). (**C**) Mean motor activity trace during CO2 exposure (n=8). (**D**) Quantification of motor activity at baseline and during CO2 exposure (n=8). (**E**) UCP1 protein levels determined by Western blotting (n=8) in interscapular brown adipose tissue (iBAT) of mice exposed to air or 45 min of 10% CO2. (**F-H**) *Ucp1* (F), *Adrb3* (G), and *Dio2* (H) gene expression levels determined by quantitative PCR in iBAT of mice exposed to air or 45 min of 10% CO2 (n=4). (**I**) iBAT temperature curves during CO2 exposure in mice anesthetized with different substances (n=4-5). The tribromoethanol control group was not stimulated with CO2. (**J**) Quantification of (I) (n=4-5). (**K**) Exemplary traces of iBAT temperature during norepinephrine treatment in mice anesthetized with different substances. (**L**) Exemplary curves of respiratory rate, body temperature and exhaled CO2 during hypoventilation (120 → 75 breaths per minute) in artificially ventilated mice. (**M**) iBAT temperature after 10 minutes of hypoventilation (n=4). Statistics: Paired t-test (B,D,M), unpaired t-test (E,F), 2-way ANOVA with uncorrected Fisher’s LSD (G), 2-way ANOVA with Tukey’s multiple comparisons (J). Data are presented as mean ± S.E.M. * p<0.05, *** p<0.001, **** p<0.0001. Detailed information on the exact test statistics is provided in Supplemental Data Table 2.

**Supplemental Figure 2.**
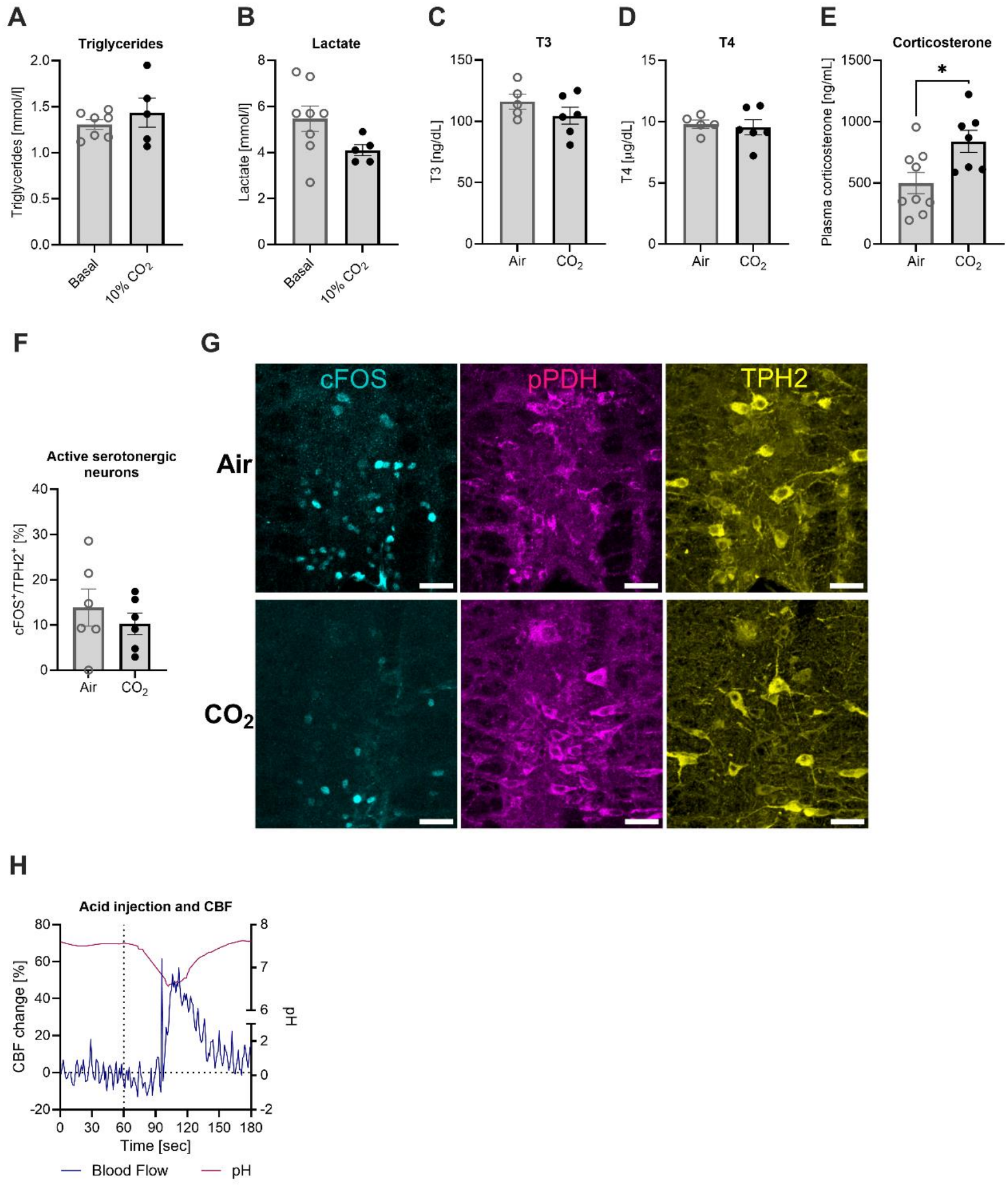
(**A-E**) Plasma levels of triglycerides (A, n=5-7), lactate (B, n=5-8), triiodothyronine T3 (C, n=5-6), thyroxine T4 (D, n=5-6), and corticosterone (E, n=7-9) after 45 min of air or 10% exposure. (**F**) Quantification of active serotonergic (cFOS^+^/TPH2^+^) cells in the raphe pallidus (RPa) after 45 min of air or 10% exposure (n=6). (**G**) Representative images of the cFOS, phosphorylated pyruvate dehydrogenase (pPDH), and tryptophan hydroxylase 2 (TPH2) staining in the RPa of controls (Air) and CO2-treated mice. Scale bar, 50 µm. (**H**) Parallel measurement of changes in cerebral blood flow by a laser Doppler probe (CBF) and pH levels using pH-sensitive microelectrodes during the injection of 200 nl of aCSF with a pH set to 3.0 into the cortex of an anesthetized mouse. Statistics: Unpaired t-test (A-F). Data are presented as mean ± S.E.M. * p<0.05. Detailed information on the exact test statistics is provided in Supplemental Data Table 2.

**Supplemental Figure 3.**
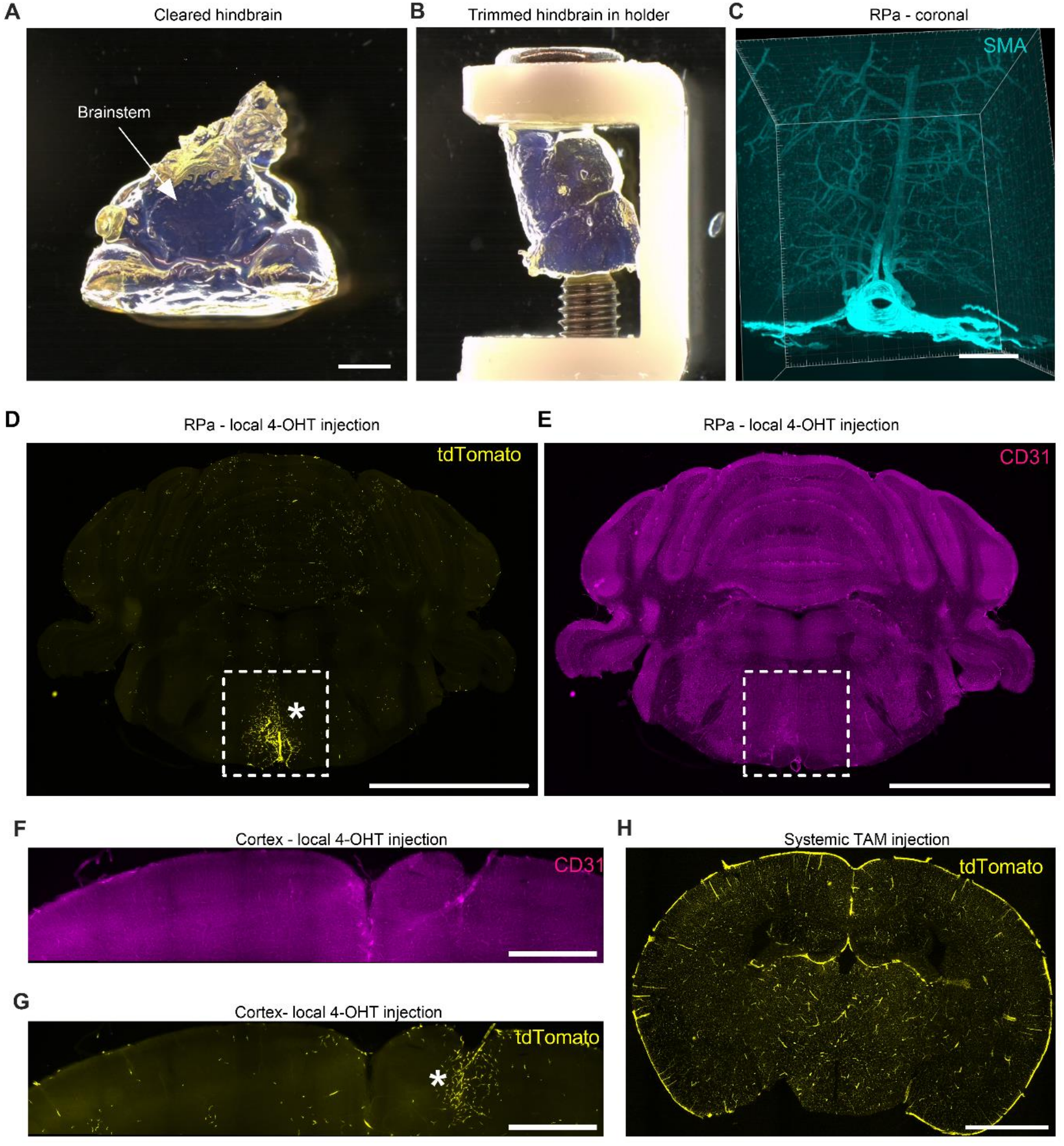
(**A**) Cleared mouse half brain, refractive-index (RI) matched in ethyl cinnamate (ECi), before trimming (about 10.3 × 10.1 mm), Scale bar, 2 mm. (**B**) Trimmed block mounted in the sample holder. The block measures about 6.2 × 6.1 × 3.7 mm. Images (A, B) were recorded under a stereomicroscope at the same magnification. (**C**) Light-sheet microscopy of cleared brainstem tissue stained for alpha smooth muscle actin (SMA) in the raphe pallidus (RPa), coronal view. Scale bar, 200 µm. (**D**) Representative image of locally induced tdTomato recombination after 4-hydroxytamoxifen (4-OHT) injection in the RPa of an Ai14.Cdh5-CreER^T2^ mouse. Scale bar, 3 mm. The box refers to Figure 4H. Star indicates injection site. (**E**) Co-staining of CD31 as a vessel marker. Scale bar, 3 mm. The box refers to Figure 4H. (**F**) Representative image of CD31 staining in the cortex after local 4-OHT injection. Scale bar, 1 mm. Star indicates injection site. (**G**) Representative image of locally induced tdTomato recombination after 4-OHT injection in the cortex. Scale bar, 1 mm. (**H**) tdTomato recombination after systemic tamoxifen injection. Scale bar, 2 mm.

**Supplemental Figure 4.**
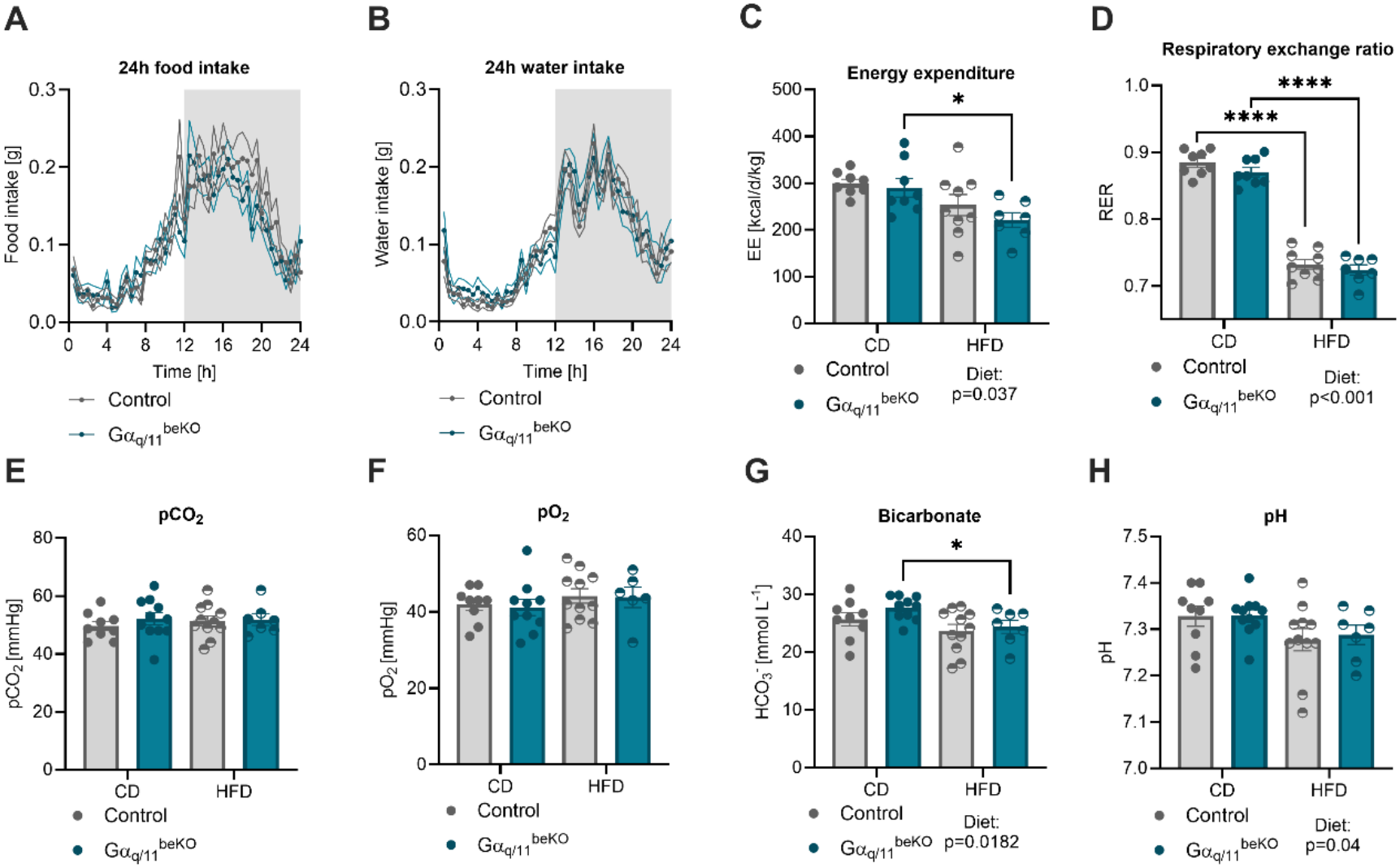
(**A**) 24-hour food intake of Gα_q/11_^beKO^ and control animals (n=24). (**B**) 24-hour water intake of Gα_q/11_^beKO^ and control animals (n=24). (**C-H**) Measurements of Gα_q/11_^beKO^ and control animals after 12 weeks of chow (CD) or high-fat diet (HFD) (n=7-9): (C) energy expenditure, (D) respiratory exchange ratio, (E) partial pressure of CO2, (F) partial pressure of O2, (G) plasma levels of bicarbonate, and (H) plasma pH levels. Statistics: 2-way ANOVA with uncorrected Fisher’s LSD (C,D,G), 2-way ANOVA (E,F,H). Data are presented as mean ± S.E.M. * p<0.05, **** p<0.0001. Detailed information on the exact test statistics is provided in Supplemental Data Table 2.

**Supplemental Figure 5.**
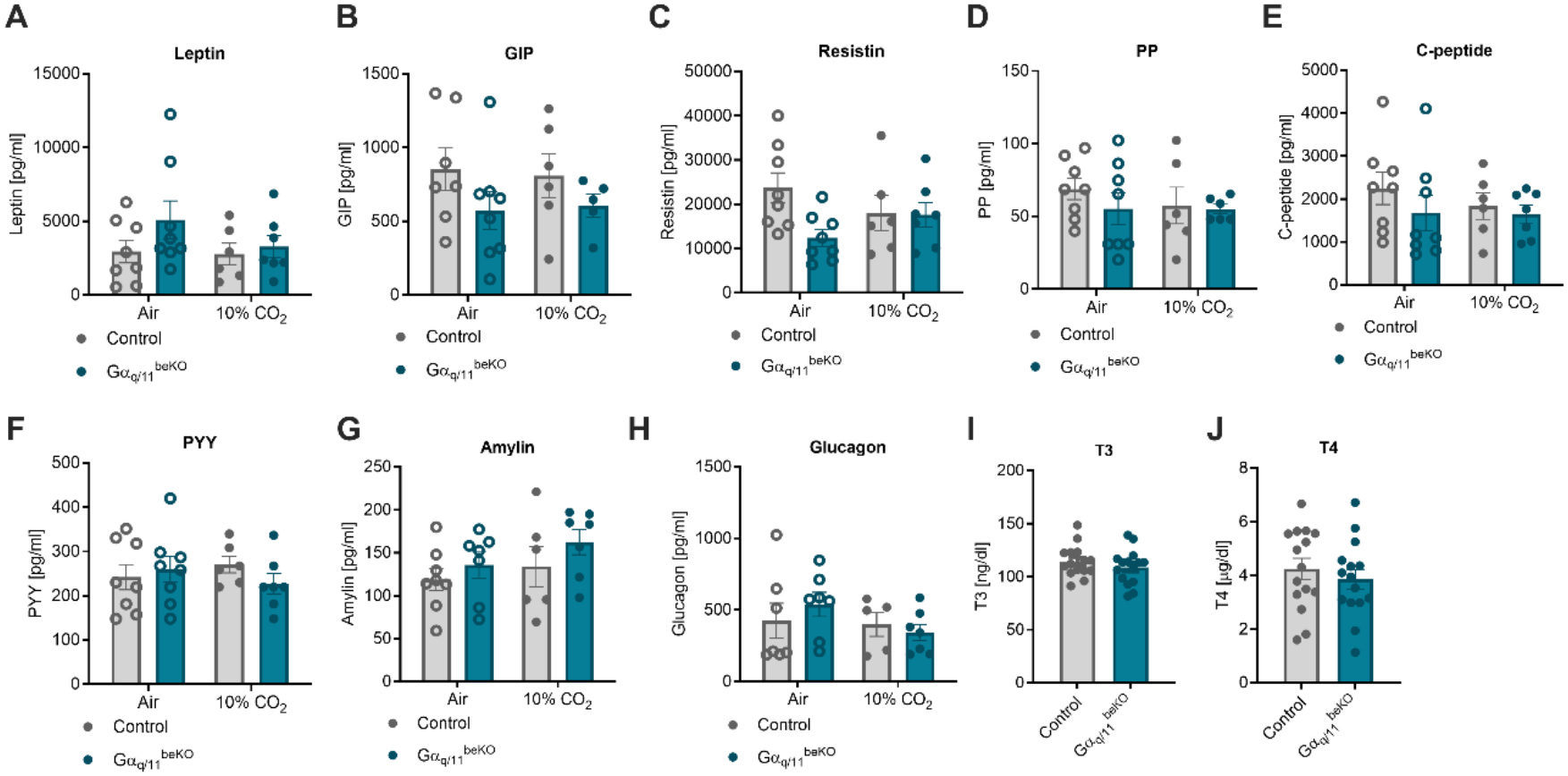
(**A-H**) Several hormones were measured in plasma of Gα_q/11_^beKO^ and control mice after 45 min of air or 10% CO2 exposure (n=6-8): (A) leptin, (B) glucose-dependent insulinotropic polypeptide (GIP), (C) resistin, (D) pancreatic polypeptide (PP), (E) C-peptide, (F) peptide YY (PYY), (G) amylin, and (H) glucagon. (**I**) Baseline triiodothyronine (T3) plasma levels of Gα_q/11_^beKO^ and control animals (n=15). (**J**) Baseline thyroxine (T4) plasma levels of Gα_q/11_^beKO^ and control animals (n=15). Statistics: 2-way ANOVA (A-H), Unpaired t-test (I,J). Data are presented as mean ± S.E.M. Detailed information on the exact test statistics is provided in Supplemental Data Table 2.

**Supplemental Table 1.** Antibodies used for immunofluorescence and Western blotting.

| **Target** | **Company (catalogue no.)** | **Dilution** | **RRID** |
|---|---|---|---|
| CD31 | Bio-Rad (MCA2388) | 1:100 | AB_2161026 |
| cFOS (DAB staining) | Novus Biologicals (NBP1-89065) | 1:4000 | AB_11035845 |
| cFOS (fluorescence staining) | Cell Signaling (2250S) | 1:1000 | AB_2247211 |
| D2R | Proteintech (55084-1-AP) | 1:200 | AB_2094980 |
| GFP | Abcam (ab13970) | 1:500 | AB_300798 |
| pPDH | Cell Signaling (37115S) | 1:500 | AB_300798 |
| SMA-Cy3 | Sigma Aldrich (C6198) | 1:400 | AB_476856 |
| TPH2 | Novus Biologicals (NB100-74555) | 1:500 | AB_1049988 |
| Tubulin | Cell Signaling (2144) | 1:1000 | AB_2210548 |
| UCP1 | Abcam (ab10983) | 1:20000 | AB_2241462 |
| Chicken IgY (Alexa Fluor 488) | Jackson ImmunoResearch (703-545-155) | 1:400 | AB_2340375 |
| Mouse (Alexa Fluor 555) | Thermo Fisher (A-21422) | 1:400 | AB_141822 |
| Mouse IgG (Alexa Fluor 488) | Invitrogen (A-21202) | 1:400 | AB_141607 |
| Rabbit IgG (Alexa Fluor 488) | Thermo Fisher Scientific (A-21206) | 1:400 | AB_2535792 |
| Rabbit IgG (Alexa Fluor 647) | Thermo Fisher Scientific (A-31573) | 1:400 | AB_2536183 |
| Rabbit IgG (Cy3) | Jackson ImmunoResearch (711-165-152) | 1:400 | AB_2307443 |
| Rabbit IgG (HRP) | DakoCytomation (P0448) | 1:2500 | AB_2617138 |
| Rat IgG (Alexa Fluor 647) | Abcam (ab150155) | 1:400 | AB_2813835 |

## Notes

### Competing Interest Statement

The authors have declared no competing interest.

## References

1. Tan CL, Knight ZA. Regulation of Body Temperature by the Nervous System. Neuron. Apr 4 2018;98(1):31–48. doi:10.1016/j.neuron.2018.02.022

2. Morrison SF, Nakamura K. Central Mechanisms for Thermoregulation. Annual review of physiology. Feb 10 2019;81:285–308. doi:10.1146/annurev-physiol-020518-114546

3. Epstein Y, Yanovich R. Heatstroke. The New England journal of medicine. Jun 20 2019;380(25):2449–2459. doi:10.1056/NEJMra1810762

4. Kiyatkin EA. Brain temperature fluctuations during physiological and pathological conditions. Eur J Appl Physiol. Sep 2007;101(1):3–17. doi:10.1007/s00421-007-0450-7

5. Rzechorzek NM, Thrippleton MJ, Chappell FM, et al. A daily temperature rhythm in the human brain predicts survival after brain injury. Brain : a journal of neurology. Jun 30 2022;145(6):2031–2048. doi:10.1093/brain/awab466

6. Behler C, Fay M, Ramadan S, Breakspear M, Behler A. Neurophysiology of brain temperature dysregulation in humans. Journal of neurophysiology. Jun 1 2026;135(6):1437–1450. doi:10.1152/jn.00418.2025

7. Mills EL, Pierce KA, Jedrychowski MP, et al. Accumulation of succinate controls activation of adipose tissue thermogenesis. Nature. Aug 2 2018;560(7716):102-+. doi:10.1038/s41586-018-0353-2

8. Tupone D, Madden CJ, Morrison SF. Central activation of the A1 adenosine receptor (A1AR) induces a hypothermic, torpor-like state in the rat. The Journal of neuroscience : the official journal of the Society for Neuroscience. Sep 4 2013;33(36):14512–25. doi:10.1523/JNEUROSCI.1980-13.2013

9. Levin LR, Buck J. Physiological roles of acid-base sensors. Research Support, N.I.H., Extramural Review. Annual review of physiology. 2015;77:347–62. doi:10.1146/annurev-physiol-021014-071821

10. Cummins EP, Strowitzki MJ, Taylor CT. Mechanisms and Consequences of Oxygen and Carbon Dioxide Sensing in Mammals. Physiological reviews. Jan 1 2020;100(1):463–488. doi:10.1152/physrev.00003.2019

11. Buchanan GF, Richerson GB. Central serotonin neurons are required for arousal to CO2. Research Support, N.I.H., Extramural Research Support, Non-U.S. Gov’t Research Support, U.S. Gov’t, Non-P.H.S. Proceedings of the National Academy of Sciences of the United States of America. Sep 14 2010;107(37):16354–9. doi:10.1073/pnas.1004587107

12. Ziemann AE, Allen JE, Dahdaleh NS, et al. The amygdala is a chemosensor that detects carbon dioxide and acidosis to elicit fear behavior. Cell. Nov 25 2009;139(5):1012–21. doi:10.1016/j.cell.2009.10.029

13. Smith HR, Leibold NK, Rappoport DA, et al. Dorsal Raphe Serotonin Neurons Mediate CO2-Induced Arousal from Sleep. The Journal of neuroscience : the official journal of the Society for Neuroscience. Feb 21 2018;38(8):1915–1925. doi:10.1523/JNEUROSCI.2182-17.2018

14. Kaur S, Wang JL, Ferrari L, et al. A Genetically Defined Circuit for Arousal from Sleep during Hypercapnia. Neuron. Dec 6 2017;96(5):1153–1167 e5. doi:10.1016/j.neuron.2017.10.009

15. Kumar NN, Velic A, Soliz J, et al. PHYSIOLOGY. Regulation of breathing by CO(2) requires the proton-activated receptor GPR4 in retrotrapezoid nucleus neurons. Research Support, N.I.H., Extramural Research Support, Non-U.S. Gov’t. Science. Jun 12 2015;348(6240):1255–60. doi:10.1126/science.aaa0922

16. Fu C, Shi L, Wei Z, et al. Activation of Phox2b-Expressing Neurons in the Nucleus Tractus Solitarii Drives Breathing in Mice. The Journal of neuroscience : the official journal of the Society for Neuroscience. Apr 10 2019;39(15):2837–2846. doi:10.1523/JNEUROSCI.2048-18.2018

17. Bhandare A, van de Wiel J, Roberts R, Braren I, Huckstepp R, Dale N. Analyzing the brainstem circuits for respiratory chemosensitivity in freely moving mice. eLife. Oct 27 2022;11doi:10.7554/eLife.70671

18. Taugher RJ, Lu Y, Wang Y, et al. The bed nucleus of the stria terminalis is critical for anxiety-related behavior evoked by CO2 and acidosis. Research Support, N.I.H., Extramural. The Journal of neuroscience : the official journal of the Society for Neuroscience. Jul 30 2014;34(31):10247–55. doi:10.1523/JNEUROSCI.1680-14.2014

19. Hale MW, Dady KF, Evans AK, Lowry CA. Evidence for in vivo thermosensitivity of serotonergic neurons in the rat dorsal raphe nucleus and raphe pallidus nucleus implicated in thermoregulatory cooling. Experimental neurology. Feb 2011;227(2):264–78. doi:10.1016/j.expneurol.2010.11.012

20. Kaur S, De Luca R, Khanday MA, et al. Role of serotonergic dorsal raphe neurons in hypercapnia-induced arousals. Nature communications. Jun 2 2020;11(1):2769. doi:10.1038/s41467-020-16518-9

21. Fierstra J, Sobczyk O, Battisti-Charbonney A, et al. Measuring cerebrovascular reactivity: what stimulus to use? The Journal of physiology. Dec 1 2013;591(23):5809–21. doi:10.1113/jphysiol.2013.259150

22. Kadoi Y, Hinohara H, Kunimoto F, et al. Diabetic patients have an impaired cerebral vasodilatory response to hypercapnia under propofol anesthesia. Stroke. Oct 2003;34(10):2399–403. doi:10.1161/01.STR.0000090471.28672.65

23. Hurr C, Patik JC, Kim K, Brothers RM. Blunted cerebral vascular responsiveness to hypercapnia in obese individuals. Research Support, Non-U.S. Gov’t. Experimental physiology. Oct 1 2017;102(10):1300–1308. doi:10.1113/EP086446

24. Cantin S, Villien M, Moreaud O, et al. Impaired cerebral vasoreactivity to CO2 in Alzheimer’s disease using BOLD fMRI. NeuroImage. Sep 15 2011;58(2):579–87. doi:10.1016/j.neuroimage.2011.06.070

25. Markus H, Cullinane M. Severely impaired cerebrovascular reactivity predicts stroke and TIA risk in patients with carotid artery stenosis and occlusion. Brain : a journal of neurology. Mar 2001;124(Pt 3):457–67. doi:10.1093/brain/124.3.457

26. Gowda R, Jaffa M, Badjatia N. Thermoregulation in brain injury. Handb Clin Neurol. 2018;157:789–797. doi:10.1016/B978-0-444-64074-1.00049-5

27. Cramer MN, Gagnon D, Laitano O, Crandall CG. Human temperature regulation under heat stress in health, disease, and injury. Physiological reviews. Oct 1 2022;102(4):1907–1989. doi:10.1152/physrev.00047.2021

28. Kenny GP, Sigal RJ, McGinn R. Body temperature regulation in diabetes. Temperature (Austin). Jan-Mar 2016;3(1):119–45. doi:10.1080/23328940.2015.1131506

29. Wenzel J, Hansen CE, Bettoni C, et al. Impaired endothelium-mediated cerebrovascular reactivity promotes anxiety and respiration disorders in mice. Proceedings of the National Academy of Sciences of the United States of America. Jan 21 2020;117(3):1753–1761. doi:10.1073/pnas.1907467117

30. Betz MJ, Enerback S. Targeting thermogenesis in brown fat and muscle to treat obesity and metabolic disease. Nature reviews Endocrinology. Feb 2018;14(2):77–87. doi:10.1038/nrendo.2017.132

31. Golozoubova V, Hohtola E, Matthias A, Jacobsson A, Cannon B, Nedergaard J. Only UCP1 can mediate adaptive nonshivering thermogenesis in the cold. FASEB J. Sep 2001;15(11):2048–50. doi:10.1096/fj.00-0536fje

32. Virtue S V-PA. Assessment of brown adipose tissue function. Frontiers in Pysiology. 2013;4(128)doi:10.3389/fphys.2013.00128

33. Refinetti R, Carlisle HJ. Thermoregulation during pentobarbital and ketamine anesthesia in rats. J Physiol (Paris). 1988;83(4):300–3.

34. Ohlson KB, Mohell N, Cannon B, Lindahl SG, Nedergaard J. Thermogenesis in brown adipocytes is inhibited by volatile anesthetic agents. A factor contributing to hypothermia in infants? Anesthesiology. Jul 1994;81(1):176–83. doi:10.1097/00000542-199407000-00024

35. Assis A P SKE, Lautherbach N, Morgan H J N, Rissato Garófalo M A, Zanon N M, Carvalho Navegantes L C, Ernestânia Chaves V. Glucocorticoids decrease thermogenic capacity and increase triacyglycerol synthesis by glycerokinase activation in the brown adipose tissue of rats. Lipids. 2022;57:313–325. doi:10.1002/lipd.12358

36. Strack A. M. BMJ, Dallman M. F. Corticosterone decreases nonshivering thermogenesis and increases lipid storage in brown adipose tissue American Physiological Society Journal. 1995;268doi:10.1152/ajpregu.1995.268.1.R183.

37. Hughes P, Dragunow M. Induction of immediate-early genes and the control of neurotransmitter-regulated gene expression within the nervous system. Pharmacol Rev. Mar 1995;47(1):133–78.

38. Kumar NN, Velic A, Soliz J, et al. Regulation of breathing by CO2 requires the proton-activated receptor GPR4 in retrotrapezoid nucleus neurons. Science. June 12, 2015 2015;348(6240):1255–1260. doi:10.1126/science.aaa0922

39. Conceicao Furber EPS, Mota CMD, Veytsman E, Morrison SF, Madden CJ. Dopaminergic input from the posterior hypothalamus to the raphe pallidus area inhibits brown adipose tissue thermogenesis. American journal of physiology Regulatory, integrative and comparative physiology. Dec 1 2021;321(6):R938–R950. doi:10.1152/ajpregu.00149.2021

40. Yang D WY, Qi T, Zhang X, Shen L, Ma J, Pang Z, Lal N K, McClatchy D B, Heydari Seradj S, Leung V H, Wang K, Xie Y, Polli F S, Maximov A, Gonzalez O C, de Lecea L, Cline H T, Augustine V, Yates III J R, Ye L. Phosphorylation of pyruvate dehydrogenase inversely associates with neuronal activity. Neuron. 2024;112:959–971. doi:10.1016/j.neuron.2023.12.015

41. Roy CS, Sherrington CS. On the Regulation of the Blood-supply of the Brain. The Journal of physiology. Jan 1890;11(1-2):85–158 17.

42. Brian JE, Jr. Carbon dioxide and the cerebral circulation. Review. Anesthesiology. May 1998;88(5):1365–86.

43. Spyropoulos D, Kleindienst L, Ehrich P, et al. Brain endothelial Galpha(q/11) signalling in cerebrovascular function and cognition of aged mice. EBioMedicine. Jun 2026;128:106283. doi:10.1016/j.ebiom.2026.106283

44. Vogel B, Wagner H, Gmoser J, et al. Touch-free measurement of body temperature using close-up thermography of the ocular surface. MethodsX. 2016;3:407–16. doi:10.1016/j.mex.2016.05.002

45. Hawkins VE, Takakura AC, Trinh A, et al. Purinergic regulation of vascular tone in the retrotrapezoid nucleus is specialized to support the drive to breathe. Research Support, N.I.H., Extramural Research Support, Non-U.S. Gov’t. eLife. Apr 7 2017;6doi:10.7554/eLife.25232

46. Tournissac M, Chaigneau E, Pfister S, et al. Neurovascular coupling and CO(2) interrogate distinct vascular regulations. Nature communications. Sep 2 2024;15(1):7635. doi:10.1038/s41467-024-49698-9

47. Aakhte M, Muller GF, Roos L, et al. Isotropic, aberration-corrected light sheet microscopy for rapid high-resolution imaging of cleared tissue. Nat Biotechnol. Nov 13 2025;doi:10.1038/s41587-025-02882-8

48. Wise RG, Ide K, Poulin MJ, Tracey I. Resting fluctuations in arterial carbon dioxide induce significant low frequency variations in BOLD signal. Research Support, Non-U.S. Gov’t. NeuroImage. Apr 2004;21(4):1652–64. doi:10.1016/j.neuroimage.2003.11.025

49. Gourhant V, Vuillot O, Claret PG, et al. Arterial pH selectively predicts critical care needs in emergency department obese patients with acute dyspnea: A prospective comparative study. The American journal of emergency medicine. Jan 2019;37(1):67–72. doi:10.1016/j.ajem.2018.04.059

50. Fleury Curado T, Pho H, Berger S, et al. Sleep-disordered breathing in C57BL/6J mice with diet-induced obesity. Sleep. Aug 1 2018;41(8)doi:10.1093/sleep/zsy089

51. Schwartz MW, Seeley RJ, Tschop MH, et al. Cooperation between brain and islet in glucose homeostasis and diabetes. Nature. Nov 7 2013;503(7474):59–66. doi:10.1038/nature12709

52. Schneeberger M, Parolari L, Das Banerjee T, et al. Regulation of Energy Expenditure by Brainstem GABA Neurons. Cell. Jul 25 2019;178(3):672–685 e12. doi:10.1016/j.cell.2019.05.048

53. Constantinescu A, Chandrasekar A, Kleindienst L, et al. Thyrotropin-releasing hormone neurons of different hypothalamic nuclei increase energy expenditure. Nature communications. Apr 15 2026;17(1)doi:10.1038/s41467-026-71617-3

54. Nakamura K, Matsumura K, Hubschle T, et al. Identification of sympathetic premotor neurons in medullary raphe regions mediating fever and other thermoregulatory functions. The Journal of neuroscience : the official journal of the Society for Neuroscience. Jun 9 2004;24(23):5370–80. doi:10.1523/JNEUROSCI.1219-04.2004

55. Madden CJ, Morrison SF. Endogenous activation of spinal 5-hydroxytryptamine (5-HT) receptors contributes to the thermoregulatory activation of brown adipose tissue. American journal of physiology Regulatory, integrative and comparative physiology. Mar 2010;298(3):R776–83. doi:10.1152/ajpregu.00614.2009

56. Brizuela M, Antipov A, Blessing WW, Ootsuka Y. Activating dopamine D2 receptors reduces brown adipose tissue thermogenesis induced by psychological stress and by activation of the lateral habenula. Scientific reports. Dec 20 2019;9(1):19512. doi:10.1038/s41598-019-56125-3

57. Yang J, Chen J, Del Carmen Vitery M, et al. PAC, an evolutionarily conserved membrane protein, is a proton-activated chloride channel. Science. Apr 26 2019;364(6438):395–399. doi:10.1126/science.aav9739

58. Duprat F, Lesage F, Fink M, Reyes R, Heurteaux C, Lazdunski M. TASK, a human background K+ channel to sense external pH variations near physiological pH. The EMBO journal. Sep 1 1997;16(17):5464–71. doi:10.1093/emboj/16.17.5464

59. Traynelis SF, Hartley M, Heinemann SF. Control of proton sensitivity of the NMDA receptor by RNA splicing and polyamines. Science. May 12 1995;268(5212):873–6. doi:10.1126/science.7754371

60. Breitwieser GE, Altamirano AA, Russell JM. Effects of pH changes on sodium pump fluxes in squid giant axon. The American journal of physiology. Oct 1987;253(4 Pt 1):C547–54. doi:10.1152/ajpcell.1987.253.4.C547

61. Trivedi B, Danforth WH. Effect of pH on the kinetics of frog muscle phosphofructokinase. The Journal of biological chemistry. Sep 10 1966;241(17):4110–2.

62. Inoue Y, Nakahara K, Maruyama K, et al. Central and peripheral des-acyl ghrelin regulates body temperature in rats. Biochem Biophys Res Commun. Jan 4 2013;430(1):278–83. doi:10.1016/j.bbrc.2012.10.137

63. Ramage LE, Akyol M, Fletcher AM, et al. Glucocorticoids Acutely Increase Brown Adipose Tissue Activity in Humans, Revealing Species-Specific Differences in UCP-1 Regulation. Cell metabolism. Jul 12 2016;24(1):130–41. doi:10.1016/j.cmet.2016.06.011

64. van Duinen MA, Schruers KRJ, Maes M, Griez EJL. CO2 challenge induced HPA axis activation in panic. Int J Neuropsychopharmacol. 2007;10(6):797–804.

65. Tschop M, Smiley DL, Heiman ML. Ghrelin induces adiposity in rodents. Nature. Oct 19 2000;407(6806):908–13. doi:10.1038/35038090

66. Somers VK, Mark AL, Abboud FM. Interaction of baroreceptor and chemoreceptor reflex control of sympathetic nerve activity in normal humans. The Journal of clinical investigation. 1991;87(6):1953–7.

67. Guyenet PG, Bayliss DA. Neural Control of Breathing and CO2 Homeostasis. Review. Neuron. Sep 2 2015;87(5):946–61. doi:10.1016/j.neuron.2015.08.001

68. Liu X, Perusse F, Bukowiecki LJ. Chronic norepinephrine infusion stimulates glucose uptake in white and brown adipose tissues. The American journal of physiology. Mar 1994;266(3 Pt 2):R914–20. doi:10.1152/ajpregu.1994.266.3.R914

69. Terzano C, Romani S, Conti V, Paone G, Oriolo F, Vitarelli A. Atrial fibrillation in the acute, hypercapnic exacerbations of COPD. Eur Rev Med Pharmacol Sci. Oct 2014;18(19):2908–17.

70. Raveling T, Boersma R, Wijkstra PJ, Duiverman ML. Clinical benefit of chronic non-invasive ventilation in severe stable COPD: a matter of persistent hypercapnia improvement. Thorax. Mar 18 2025;80(4):202–208. doi:10.1136/thorax-2024-221899

71. Driver ID, Whittaker JR, Bright MG, Muthukumaraswamy SD, Murphy K. Arterial CO2 Fluctuations Modulate Neuronal Rhythmicity: Implications for MEG and fMRI Studies of Resting-State Networks. The Journal of Neuroscience. August 17, 2016 2016;36(33):8541–8550. doi:10.1523/jneurosci.4263-15.2016

72. Xu F, Uh J, Brier MR, et al. The influence of carbon dioxide on brain activity and metabolism in conscious humans. Journal of cerebral blood flow and metabolism : official journal of the International Society of Cerebral Blood Flow and Metabolism. Jan 2011;31(1):58–67. doi:10.1038/jcbfm.2010.153

73. Randerath WJ, Fanfulla F, Pepin JL. Nocturnal hypercapnia in obstructive sleep apnoea and obesity hypoventilation: from pathophysiology to measurement and treatment. Eur Respir Rev. Apr 2026;35(180)doi:10.1183/16000617.0260-2025

74. Jaitovich A, Barreiro E. Skeletal Muscle Dysfunction in Chronic Obstructive Pulmonary Disease. What We Know and Can Do for Our Patients. American journal of respiratory and critical care medicine. 2018;198(2):175–186.

75. Masa J F PJL, Borel J C, Mokhles B, Murphy P B, Sánchez-Quiroga M A. Obesity hypoventilation syndrome. European Respiratory Review. 2019;28(151):180097. doi:10.1183/16000617.0097-2018

76. Saiyed R RCM, Carroll M, Koliboski C M, Stewart T M, Brogadir C D, Kenny A S, Petersen E K E, Carley D W, Weese-Mayer D E. Congenital central hypoventilation syndrome (CCHS): Circadian temperature variation Pediatric Pulmonology. 2016;51(3):300–307. doi:10.1002/ppul.23236.

77. Takahashi T M SGA, Soya S, Abe M, Sakurai K, Ishikawa K, Yanagisawa M, Hama H, Hasegawa E, Miyawaki A, Sakimura K, Takahashi M, Sakurai T. A discrete neuronal circuit induces a hibernation-like state in rodents. Nature. 2020;583(7814):109–114. doi:10.1038/s41586-020-2163-6.

78. Bickler PE. CO2 balance of a heterothermic rodent: comparison of sleep, torpor, and awake states. The American journal of physiology. Jan 1984;246(1 Pt 2):R49–55. doi:10.1152/ajpregu.1984.246.1.R49

79. Du B, Tandoc MC, Mack ML, Siegel JA. Indoor CO2concentrations and cognitive function: A critical review. Indoor Air. 2020;30(6):1067–1082.

80. Ridder DA, Lang MF, Salinin S, et al. TAK1 in brain endothelial cells mediates fever and lethargy. Research Support, Non-U.S. Gov’t. J Exp Med. Dec 19 2011;208(13):2615–23. doi:10.1084/jem.20110398

81. Wettschureck N, Rutten H, Zywietz A, et al. Absence of pressure overload induced myocardial hypertrophy after conditional inactivation of Galphaq/Galpha11 in cardiomyocytes. Research Support, Non-U.S. Gov’t. Nature medicine. Nov 2001;7(11):1236–40. doi:10.1038/nm1101-1236

82. Sorensen I, Adams RH, Gossler A. DLL1-mediated Notch activation regulates endothelial identity in mouse fetal arteries. Blood. May 28 2009;113(22):5680–8. doi:10.1182/blood-2008-08-174508

83. Madisen L, Zwingman TA, Sunkin SM, et al. A robust and high-throughput Cre reporting and characterization system for the whole mouse brain. Nature neuroscience. Jan 2010;13(1):133–40. doi:10.1038/nn.2467

84. Schuchmann S, Schmitz D, Rivera C, et al. Experimental febrile seizures are precipitated by a hyperthermia-induced respiratory alkalosis. Nature medicine. Jul 2006;12(7):817–23. doi:10.1038/nm1422

85. Csaszar E, Lenart N, Cserep C, et al. Microglia modulate blood flow, neurovascular coupling, and hypoperfusion via purinergic actions. The Journal of experimental medicine. Mar 7 2022;219(3)doi:10.1084/jem.20211071

86. Voipio J, Kaila K. Interstitial PCO2 and pH in rat hippocampal slices measured by means of a novel fast CO2/H(+)-sensitive microelectrode based on a PVC-gelled membrane. Pflugers Archiv : European journal of physiology. May 1993;423(3-4):193–201. doi:10.1007/BF00374394

87. Kirst C, Skriabine S, Vieites-Prado A, et al. Mapping the Fine-Scale Organization and Plasticity of the Brain Vasculature. Cell. Feb 20 2020;180(4):780–795 e25. doi:10.1016/j.cell.2020.01.028

88. Horl D, Rojas Rusak F, Preusser F, et al. BigStitcher: reconstructing high-resolution image datasets of cleared and expanded samples. Nature methods. Sep 2019;16(9):870–874. doi:10.1038/s41592-019-0501-0

