## Supplemental Table 2 for "Carbon dioxide regulates thermogenesis and metabolism through a central perfusion-dependent mechanism"

**Supplemental Table 2.** Results of statistical analyses.

### Figure 1

| Figure panel | Parameter | Number of groups | Group sizes | Test | Statistic | p value | Pairwise comparison | | Adjusted p value |
|---|---|---|---|---|---|---|---|---|---|
| (A) Body temperature before and after 45-min 10% $CO_2$ exposure | Body temperature | 2 | n=8 | Unpaired t-test | t=5.544, df=14 | <0.0001 | | | |
| (C) iBAT temperature before and after 45-min 10% $CO_2$ exposure | iBAT skin surface temperature | 2 | n=8 | Unpaired t-test | t=5.766, df=14 | <0.0001 | | | |
| (E) Delta iBAT and body temperature change per minute during 10% $CO_2$ exposure | Slope | 2 | n=7 | 2-Way ANOVA | Time: F (1.710, 23.94) = 25.83<br>Tissue: F (1, 14) = 0.05760<br>TimexTissue: F (2, 28) = 6.980 | Time: <0.0001<br>Tissue: 0.8138<br>TimexTissue: 0.0035 | Tukey's multiple comparisons test | 15: iBAT vs. Body<br>30: iBAT vs. Body<br>45: iBAT vs. Body<br>iBAT<br>15 vs 30<br>25 vs 45<br>30 vs 45<br>Body<br>15 vs 30<br>25 vs 45<br>30 vs 45 | 0.0085<br>0.1750<br>0.4440<br>iBAT<br>0.0076<br>0.0003<br>0.0598<br>Body<br>0.3891<br>0.0593<br>0.0248 |
| (F) Body temperature before and after 30-min 10% $CO_2$ exposure under anesthesia | Body temperature | 2 | n=7 | Unpaired t-test | t=2.700, df=12 | 0.0193 | | | |
| (H) iBAT temperature before and after 30-min | iBAT skin surface temperature | 2 | n=7 | Unpaired t-test | t=4.376, df=12 | 0.0009 | | | |

| | | | | | | | | | |
|---|---|---|---|---|---|---|---|---|---|
| 10% $CO_2$ exposure under anesthesia | | | | | | | | | |
| (J) Delta iBAT and body temperature change per minute during 10% $CO_2$ exposure under anesthesia | Slope | 2 | n=7 | 2-Way ANOVA | Time: F (1.747, 20.96) = 18.83<br>Tissue: F (1, 12) = 7.282 TimexTissue: F (2, 24) = 3.825 | Time: <0.0001<br>Tissue: 0.0194<br>TimexTissue: 0.0361 | Tukey's multiple comparisons test | 10: iBAT vs. Body<br>20: iBAT vs. Body<br>30: iBAT vs. Body<br>iBAT<br>10 vs 20<br>10 vs 30<br>20 vs 30<br>Body<br>10 vs 20<br>10 vs 30<br>20 vs 30 | 0.017<br>0.0410<br>0.5940<br>iBAT<br>0.0551<br>0.2789<br>0.0173<br>Body<br>0.0046<br>0.2944<br>0.0230 |
| (K) Body temperature basal and after 10% $CO_2$ in not ventialted mice under anesthesia | Body temperature | 2 | n=5 | Mann Whitney test | U=12<br>Sum of ranks<br>Before 28<br>10% $CO_2$ 27 | 0.9365 | | | |
| (L) Basal body temperature of ventilated and not ventialed animals under anesthesia | Body temperature | 2 | n=6 | Paired t-test | t=5.429, df=2 | 0.0323 | | | |
| (N) Body temperature during control and hypoventilation under anesthesia | Body temperature | 2 | n=4 | Paired t-test | t=7.328, df=3 | 0.0052 | | | |
| (P) Areo over the curve of the iBAT temperature during 10% $CO_2$ or 10% $CO_2$ following a bicarbonate injection | Area over curve | 2 | n=4 | Unpaired t-test | t=4.580, df=6 | 0.0038 | | | |

### Figure 2

| Figure panel | Parameter | Number of groups | Group sizes | Test | Statistic | p value | Pairwise comparison | | Adjusted p value |
|---|---|---|---|---|---|---|---|---|---|
| (C) cFOS positive cells per $mm^2$ in the RTN in animals sacrifice after a treatment with air or 10% $CO_2$ for 45 minutes, 60 minute or 120 minutes after treatment | cFOS positive cells per $mm^2$ | 4 | n=7 | Kruskal-Wallis test | H=17.68 | 0.0005 | Dunn's multiple comparisons test | Air vs. +0<br>Air vs. +60<br>Air vs. +120<br>+0 vs. +60<br>+0 vs. +120<br>+60 vs. +120 | 0.0558<br>0.0002<br>0.1372<br>0.7120<br>>0.9999<br>0.3562 |
| (D) cFOS positive cells per $mm^2$ in the NTS in animals sacrifice after a treatment with air or 10% $CO_2$ for 45 minutes, 60 minute or 120 minutes after treatment | cFOS positive cells per $mm^2$ | 4 | n=7-8 | One-way ANOVA | F (3, 26)=2.120 | 0.109 | | | |
| (E) cFOS positive cells per $mm^2$ in the POA in animals sacrifice after a treatment with air or 10% $CO_2$ for 45 minutes, 60 minute or 120 minutes after treatment | cFOS positive cells per $mm^2$ | 4 | n=3-7 | One-way ANOVA | F(3, 17)=0.5291 | 0.2101 | | | |

| | | | | | | | | | |
|---|---|---|---|---|---|---|---|---|---|
| (F) cFOS positive cells per $mm^2$ in the DMH in animals sacrifice after a treatment with air or 10% $CO_2$ for 45 minutes, 60 minute or 120 minutes after treatment | cFOS positive cells per $mm^2$ | 4 | n=3-6 | Kruskal-Wallis test | H=5.567 | 0.1295 | | | |
| (G) cFOS positive cells per $mm^2$ in the RPa in animals sacrifice after a treatment with air or 10% $CO_2$ for 45 minutes, 60 minute or 120 minutes after treatment | cFOS positive cells per $mm^2$ | 4 | n=7 | One-way ANOVA | F(3, 24)=1.962 | 0.0004 | Tukey's multiple comparisons test | Air vs. +0<br>Air vs. +60<br>Air vs. +120<br>+0 vs. +60<br>+0 vs. +120<br>+60 vs. +120 | 0.0084<br>0.6667<br>0.9453<br>0.0005<br>0.0022<br>0.9334 |
| (I) Activated D2R neurons measured by percentage of $cFOS^+$ and $D2R^+$ cells | $cFOS^+/D2R^+$ cells | 2 | n=6 | Unpaired t-test | t=2.120, df=10 | 0.06 | | | |
| (J) Inactive D2R neurons measured by percentage of $pPDH^+$ and $D2R^+$ positive cells | $pPDH^+/D2R^+$ cells | 2 | n=6 | Unpaired t-test | t=2.303, df=10 | 0.044 | | | |
| (K) Inactive seronergic neurons measured by percentage of $pPDH^+$ and $TPH2^+$ cells. | $pPDH^+/TPH2^+$ cells | 2 | n=6 | Mann Whitney test | U=18<br>Sum of ranks<br>Air 39<br>$CO_2$ 39 | >0.9999 | | | |

| | | | | | | |
|---|---|---|---|---|---|---|
| (O) Percentage temperature change of iBAT skin surface temperature in mice under anesthesia injected with control or pH 3 injections | iBAT skin surface temperature | 2 | n=6 | Mann Whitney test | U=2<br>Sum of ranks<br>Control 55<br>ph3 23 | 0.0087 |

### Figure 3

| Figure panel | Parameter | Number of groups | Group sizes | Test | Statistic | p value | Pairwise comparison | Adjusted p value |
|---|---|---|---|---|---|---|---|---|
| (C) Area over curve of pH measurements in control or $G\alpha_{q/11}^{beKO}$ mice during a 3-min 10% $CO_2$ exposure under anesthesia | Area over curve | 2 | n=7-12 stimulations | Unpaired t-test | t=2.499, df=21 | 0.0208 | | |

| | | | | | | | | | |
|---|---|---|---|---|---|---|---|---|---|
| (D) iBAT skin surface temperature in control and $G\alpha_{q/11}^{beKO}$ mice basal and during 15-min or 10% $CO_2$ treatment | iBAT skin surface temperature | 4 | n=9 | 2-Way repeated measure ANOVA | Treatment: F (1, 16) = 81.81 Genotype: F (1, 16) = 4.299 Interaction: F (1, 16) = 24.81 | Treatment: <0.0001 Genotype: 0.0546 Interaction: 0.0001 | Uncorrected Fisher's LSD | Basal<br>Control vs. $G\alpha_{q/11}^{beKO}$ | 0.5647 |
| | | | | | | | | 10% CO2<br>Control vs. $G\alpha_{q/11}^{beKO}$ | 0.0002 |
| | | | | | | | | Control<br>Basal vs. 10% $CO_2$ | 0.0110 |
| | | | | | | | | $G\alpha_{q/11}^{beKO}$<br>Basal vs. 10% $CO_2$ | <0.0001 |
| (G) Body temperature in control and $G\alpha_{q/11}^{beKO}$ mice basal and during 15-min or 10% $CO_2$ treatment | Body temperature | 4 | n=8-9 | Mixed-effects model (REML) | Treatment: F (1, 30) = 1.080 Genotype: F (1, 30) = 5.088 Interaction: F (1, 30) = 7.018 | Treatment: 0.3071 Genotype: 0.0315 Interaction: 0.0127 | Uncorrected Fisher's LSD | | |
| (H) Eye surface temperature in control and Gαq/11beKO mice basal and during 15-min or 10% $CO_2$ treatment | Eye temperature | 4 | n=7 | 2-Way repeated measure ANOVA | Treatment: F (1, 12) = 18.37 Genotype: F (1, 12) = 7.279 Interaction: F (1, 12) = 5.604 | Treatment: 0.0011 Genotype: 0.0194 Interaction: 0.0356 | Uncorrected Fisher's LSD | Basal<br>Control vs. $G\alpha_{q/11}^{beKO}$ | 0.9721 |
| | | | | | | | | 10% CO2<br>Control vs. $G\alpha_{q/11}^{beKO}$ | 0.0016 |
| | | | | | | | | Control<br>Basal vs. 10% $CO_2$ | 0.1999 |
| | | | | | | | | $G\alpha_{q/11}^{beKO}$<br>Basal vs. 10% $CO_2$ | 0.0005 |

### Figure 4

| Figure panel | Parameter | Number of groups | Group sizes | Test | Statistic | p value | Pairwise comparison | | Adjusted p value |
|---|---|---|---|---|---|---|---|---|---|
| (F) Vesseldiameter in μm when solution pH is either at 7.4 or 6.9 | Vessel diameter | 2 | n=5 | Paired t-test | t=4.038, df=4 | 0.0156 | | | |
| (G) Percentage of tdTomato positive vessels compared to total vessel length | tdTomato recombination | 4 | n=3-8 | One-way ANOVA | F=12.43 (3,19) | <0.0001 | Tukey's multiple comparisons test | Cortex control vs. Cortex | <0.0001 |
| | | | | | | | | Cortex control vs. i.p. tam | <0.0001 |
| | | | | | | | | Cortex control vs. RPa | 0.0002 |
| | | | | | | | | Cortex vs. i.p. tam | 0.3814 |
| | | | | | | | | Cortex vs. RPa | 0.8889 |
| | | | | | | | | i.p. tam vs. RPa | 0.9039 |
| (J) Percentage change in iBAT skin surface temperature in Cre- and Cre+ animals injected with Hydroxytamoxifen in the RPa during a 45-min 10% $CO_2$ exposure | iBAT skin surface temperature | 2 | n=3-5 | Unpaired t-test | t=3.160, df=6 | 0.0196 | | | |

### Figure 5

| Figure panel | Parameter | Number of groups | Group sizes | Test | Statistic | p value | Pairwise comparison | Adjusted p value |
|---|---|---|---|---|---|---|---|---|

| | | | | | | | | | |
|---|---|---|---|---|---|---|---|---|---|
| (A) Baseline pH in control or $G\alpha_{q/11}^{beKO}$ mice | pH level | 2 | n=8 | Mann Whitney test | U=0<br>Sum of ranks<br>Control 100<br>$G\alpha_{q/11}^{beKO}$ 36 | 0.0002 | | | |
| (B) cFOS positive cells per $mm^2$ in the RPa in control or $G\alpha_{q/11}^{beKO}$ mice | cFOS positive cells | 2 | n=6-8 | Unpaired t-test | t=2.865, df=12 | 0.0142 | | | |
| (D) Average activity measured in revolutions during light and dark phase in control or $G\alpha_{q/11}^{beKO}$ mice | Revolutions in running wheel | 4 | n=6-8 | 2-Way repeated measure ANOVA | Time: F (1, 12) = 50.99<br>Genotype: F (1, 12) = 3.727<br>Interaction: F (1, 12) = 1.494 | Time: <0.0001<br>Genotype: 0.0775<br>Interaction: 0.2450 | Uncorrected Fisher's LSD | Light<br>Control vs. $G\alpha_{q/11}^{beKO}$<br><br>Dark<br>Control vs. $G\alpha_{q/11}^{beKO}$<br><br>Control<br>Light vs. Dark<br><br>$G\alpha_{q/11}^{beKO}$<br>Light vs. Dark | <br>0.5524<br><br><br>0.0339<br><br><br>0.0001<br><br><br>0.0007 |
| (E) Mean motor avtivity over 24h in control or $G_{\alpha q/11}^{beKO}$ mice | Counts measured with telemetry | 2 | n=16 | Unpaired t-test | t=3.284, df=30 | 0.0026 | | | |
| (F) Body weight in control or $G\alpha_{q/11}^{beKO}$ mice | Body weight | 2 | n=18 | Unpaired t-test | t=0.1233, df=34 | 0.9026 | | | |
| (G) Percentage fat mass of body weight in control or $G\alpha_{q/11}^{beKO}$ mice | Fat mass | 2 | n=17-18 | Unpaired t-test | t=3.022, df=33 | 0.0048 | | | |

| | | | | | | | | | |
|---|---|---|---|---|---|---|---|---|---|
| (H) Percentage lean mass of body weight in control or $G\alpha_{q/11}^{beKO}$ mice | Lean mass | 2 | n=17-18 | Unpaired t-test | t=3.076, df=33 | 0.0042 | | | |
| (i) Percentage rpWAT weight compared to total body weight in control or $G\alpha_{q/11}^{beKO}$ mice | Percentage rpWAT weight | 2 | n=8 | Unpaired t-test | t=2.463, df=14 | 0.0274 | | | |
| (J) Percentage iBAT weight compared to total body weight in control or $G\alpha_{q/11}^{beKO}$ mice | Percentage iBAT weight | 2 | n=8 | Unpaired t-test | t=1.228, df=14 | 0.2396 | | | |
| (L) Percentage fat mass of body weight in control or $G\alpha_{q/11}^{beKO}$ mice before and after high fat diet exposure | Fat mass | 4 | n=8-12 | 2-way ANOVA | Treatment: F (1, 38) = 52.11 Genotype: F (1, 38) = 6.193 Interaction: F (1, 38) = 0.08674 | Treatment: <0.0001 Genotype: 0.0173 Interaction: 0.7700 | Uncorrected Fisher's LSD | CD<br>Control vs. $G\alpha_{q/11}^{beKO}$<br><br>HFD<br>Control vs. $G\alpha_{q/11}^{beKO}$<br><br>Control<br>CD vs. HFD<br><br>$G\alpha_{q/11}^{beKO}$<br>CD vs. HFD | <br>0.1171<br><br><br>0.0640<br><br><br><0.0001<br><br><br><0.0001 |

| | | | | | | | | | |
|---|---|---|---|---|---|---|---|---|---|
| (M) Percentage lean mass of body weight in control or $G\alpha_{q/11}^{beKO}$ mice before and after high fat diet exposure | Lean mass | 4 | n=8-12 | 2-way ANOVA | Treatment: $F (1, 40) = 64.27$ Genotype: $F (1, 40) = 6.422$ Interaction: $F (1, 40) = 0.1924$ | Treatment: <0.0001<br>Genotype: 0.0173<br>Interaction: 0.6633 | Uncorrected Fisher's LSD | CD<br>Control vs. Gαq/11beKO<br><br>HFD<br>Control vs. Gαq/11beKO<br><br>Control<br>CD vs. HFD<br><br>Gαq/11beKO<br>CD vs. HFD | <br>0.1239<br><br>0.0530<br><br><br><0.0001<br><br><br><0.0001 |
| (N) Calculated metabolizable energy by weight gain efficiency in control or $G\alpha_{q/11}^{beKO}$ mice before and after high fat diet exposure | Metabolizable energy | 4 | n=7-9 | 2-way ANOVA | Treatment: $F (1, 27) = 0.8371$ Genotype: $F (1, 40) = 6.422$ Interaction: $F (1, 27) = 6.983$ | Treatment: <0.0001<br>Genotype: 0.0135<br>Interaction: 0.3683 | Uncorrected Fisher's LSD | CD<br>Control vs. $G\alpha_{q/11}^{beKO}$<br><br>HFD<br>Control vs. $G\alpha_{q/11}^{beKO}$<br><br>Control<br>CD vs. HFD<br><br>$G\alpha_{q/11}^{beKO}$<br>CD vs. HFD | <br>0.2384<br><br><br>0.0168<br><br><br><0.0001<br><br><br><0.0001 |
| (O) Blood glucose levels in control or $G\alpha_{q/11}^{beKO}$ mice basal and after a 45-min 10% $CO_2$ exposure | Glucose levels | 4 | n=6-7 | 2-Way repeated measure ANOVA | Treatment: $F (1, 11) = 73.03$<br>Genotype: $F (1, 11) = 8.423$<br>Interaction: $F (1, 11) = 0.5526$ | Treatment: <0.0001<br>Genotype: 0.0144<br>Interaction: 0.4728 | Uncorrected Fisher's LSD | Basal<br>Control vs. $G\alpha_{q/11}^{beKO}$<br><br>10% $CO_2$<br>Control vs. $G\alpha_{q/11}^{beKO}$<br><br>Control<br>Basal vs. 10% $CO_2$<br><br>$G\alpha_{q/11}^{beKO}$<br>Basal vs. 10% $CO_2$ | <br>0.1009<br><br><br>0.0136<br><br><br>0.0001<br><br><br><0.0001 |

| | | | | | | | | | |
|---|---|---|---|---|---|---|---|---|---|
| (P) Insulin levels in control or $G\alpha_{q/11}^{beKO}$ mice basal and after a 45-min 10% $CO_2$ exposure | Insulin levels | 4 | n=6-8 | 2-way ANOVA | Treatment: F (1, 23) = 2.569<br>Genotype: F (1, 23) = 2.679<br>Interaction: F (1, 23) = 1.055 | Treatment: 0.1226<br>Genotype:0.1153<br>Interaction: 0.3151 | | | |
| (Q) Corticosterone levels in control or $G\alpha_{q/11}^{beKO}$ mice basal and after a 45-min 10% $CO_2$ exposure | Corticosterone levels | 4 | n=6-8 | 2-way ANOVA | Treatment: F (1, 23) = 50.97 Genotype: F (1, 23) = 0.003430<br>Interaction: F (1, 23) = 0.6479 | Treatment: <0.0001<br>Genotype: 0.9538<br>Interaction: 0.4291 | Uncorrected Fisher's LSD | Basal<br>Control vs. $G\alpha_{q/11}^{beKO}$<br><br>10% CO2<br>Control vs. $G\alpha_{q/11}^{beKO}$<br><br>Control<br>Basal vs. 10% $CO_2$<br><br>Gαq/11beKO<br>Basal vs. 10% $CO_2$ | <br>0.5242<br><br><br>0.6210<br><br><br><0.0001<br><br><br>0.0002 |
| (R) Ghrelin levels in control or $G\alpha_{q/11}^{beKO}$ mice basal and after a 45-min 10% $CO_2$ exposure | Ghrelin levels | 4 | n=6-8 | Mixed-effects model (REML) | Treatment: F (1, 24) = 24.72 Genotype: F (1, 24) = 5.009<br>Interaction: F (1, 24) = 3.299 | Treatment: <0.0001<br>Genotype: 0.0348<br>Interaction: 0.0818 | Uncorrected Fisher's LSD | Basal<br>Control vs. $G\alpha_{q/11}^{beKO}$<br><br>10% CO2<br>Control vs. $G\alpha_{q/11}^{beKO}$<br><br>Control<br>Basal vs. 10% $CO_2$<br><br>Gαq/11beKO<br>Basal vs. 10% $CO_2$ | <br>0.7596<br><br><br>0.0107<br><br><br>0.0361<br><br><br><0.0001 |
| (T) Area under the curve of the glucose tolerance test in control or $G\alpha_{q/11}^{beKO}$ mice | Area under the curve | 2 | n=23-24 | Unpaired t test | t=2.529, df=45 | 0.015 | | | |

| | | | | | | |
| --- | --- | --- | --- | --- | --- | --- |
| (V) Area over the curve of the insulin tolerance test in control or $G\alpha_{q/11}^{beKO}$ mice | Area over the curve | 2 | n=19-20 | Unpaired t test | t=2.236, df=37 | 0.0315 |

### Figure S1

| Figure panel | Parameter | Number of groups | Group sizes | Test | Statistic | p value | Pairwise comparison | Adjusted p value |
| --- | --- | --- | --- | --- | --- | --- | --- | --- |
| (B) Tail temperature basal, and after 15 and 45-min 10% $CO_2$ exposure | Tail surface temperature | 3 | n=8 | Mixed-effects model (REML) | F (1.739, 11.30) = 0.8305 | Treatment: 0.4453 | | |
| (D) Area under the curve of (C) | Area under the curve | 2 | n=7-8 | Paired t-test | t=7.067, df=7 | 0.0002 | | |
| (E) UCP1 protein levels measured with Western Blot | UCP1 protein level | 2 | n=8 | Unpaired t-test | t=0.9207, df=14 | 0.3728 | | |
| (F) *Ucp1* gene expression levels | $2^{-\Delta\Delta Ct}$ | 2 | n=8 | Unpaired t-test | t=1.627, df=14 | 0.126 | | |

| | | | | | | | | | |
|---|---|---|---|---|---|---|---|---|---|
| (G) Percentage temperature change in *Ucp1* control and KO mice during 45-min air or 10% $CO_2$ treatment | iBAT skin surface temperature | 4 | n=2-4 | 2-way ANOVA | Treatment: F (1, 9) = 13.43<br>Genotype: F (1, 9) = 1.781<br>Interaction: F (1, 9) = 3.544 | Treatment: 0.0052<br>Genotype: 0.2148<br>Interaction: 0.0924 | Uncorrected Fisher's LSD | Air:Ucp1+/- vs. $CO_2$:Ucp1+/- | 0.1796 |
| | | | | | | | | Air:Ucp1-/- vs. $CO_2$:Ucp1-/- | 0.0066 |
| | | | | | | | | $CO_2$:Ucp1+/- vs. $CO_2$:Ucp1-/- | 0.0379 |
| (J) iBAT skin surface temperature under anesthesia basal and a 30-min 10% $CO_2$ exposure | iBAT skin surface temperature | 3 | n=4-5 | 2-way ANOVA | Anesthesia: F (2, 10) = 15.04<br>Treatment: F (1, 10) = 10.90<br>Interaction: F (2, 10) = 14.50 | Anesthesia: 0.0010<br>Treatment: 0.0080<br>Interaction: 0.0011 | Tukey’s multiple comparisons | Basal | |
| | | | | | | | | Tribromotehanol vs. Ketamine/Xylazine | <0.0001 |
| | | | | | | | | Tribromotehanol vs. Pentobarbital | <0.0001 |
| | | | | | | | | Ketamine/Xylazine vs. Pentobarbital | 0.2591 |
| | | | | | | | | 10% $CO_2$ | |
| | | | | | | | | Tribromotehanol vs. Ketamine/Xylazine | 0.3158 |
| | | | | | | | | Tribromotehanol vs. Pentobarbital | 0.3305 |
| | | | | | | | | Ketamine/Xylazine vs. Pentobarbital | 0.9931 |
| | | | | | | | | Tribromotehanol | |
| | | | | | | | | Basal vs. 10% $CO_2$ | 0.0001 |
| | | | | | | | | Ketamine/Xylazine | |
| | | | | | | | | Basal vs. 10% $CO_2$ | 0.2547 |
| | | | | | | | | Pentobarbital | |
| | | | | | | | | Basal vs. 10% $CO_2$ | 0.4811 |
| (M) iBAT skin surface temperature during control and hypoventilation under anesthesia | iBAT skin surface temperature | 2 | n=4 | Paired t-test | t=3.308, df=3 | 0.0455 | | | |

### Figure S2

| Figure panel | Parameter | Number of groups | Group sizes | Test | Statistic | p value |
| --- | --- | --- | --- | --- | --- | --- |
| (A) Plasma levels of triglycerides basal and after a 45-min 10% $CO_2$ treatment | Plasma triglycerides | 2 | n=5-7 | Unpaired t-test | t=0.8910, df=10 | 0.3939 |
| (B) Plasma levels of Lactate basal and after a 45-min 10% $CO_2$ treatment | Plasma lactate | 2 | n=5-8 | Unpaired t-test | t=1.853, df=11 | 0.0909 |
| (C) Plasma levels of T3 after a 45-min air or 10% $CO_2$ treatment | Plasma T3 | 2 | n=5-6 | Unpaired t-test | t=1.232, df=9 | 0.2491 |
| (D) Plasma levels of T4 after a 45-min air or 10% $CO_2$ treatment | Plasma T4 | 2 | n=5-6 | Unpaired t-test | t=0.3323, df=9 | 0.7473 |
| (E) Plasma levels of corticosterone after a 45-min air or 10% $CO_2$ treatment | Plasma corticosterone | 2 | n=7-9 | Unpaired t-test | t=2.698, df=14 | 0.0173 |
| (F) Percentage of $cFOS^+$ and $TPH2^+$ cells in the raphe pallidus after a 45-min air or 10% $CO_2$ treatment | $cFOS^+$ and $TPH2^+$ cells | 2 | n=6 | Unpaired t-test | t=0.7567, df=10 | 0.4667 |

### Figure S4

| Figure panel | Parameter | Number of groups | Group sizes | Test | Statistic | p value | Pairwise comparison | | Adjusted p value |
| --- | --- | --- | --- | --- | --- | --- | --- | --- | --- |
| (C) Energy expenditure in control or $G\alpha_{q/11}^{beKO}$ mice before and after high fat diet exposure | kcal per day per kg body weight | 4 | n=7-9 | 2-way ANOVA | Treatment: F (1, 28) = 10.02<br>Genotype: F (1, 28) = 1.304<br>Interaction: F (1, 28) = 0.3766 | Treatment: 0.5444<br>Genotype: 0.0037<br>Interaction: 0.2631 | Uncorrected Fisher's LSD | CD<br>Control vs. Gαq/11beKO | 0.7104 |
| | | | | | | | | HFD<br>Control vs. Gαq/11beKO | 0.2265 |
| | | | | | | | | Control<br>CD vs. HFD | 0.0728 |
| | | | | | | | | Gαq/11beKO<br>CD vs. HFD | 0.0150 |
| (D) Respiratory exchange ratio in control or $G\alpha_{q/11}^{beKO}$ mice before and after high fat diet exposure | Ratio between volume of carbon dioxide produced by the body and the amount of oxygen consumed | 4 | n=7-9 | 2-way ANOVA | Treatment:F (1, 28) = 430.4 Genotype: F (1, 28) = 2.515<br>Interaction: F (1, 28) = 0.1354 | Treatment: 0.7156<br>Genotype: <0.0001<br>Interaction: 0.1240 | Uncorrected Fisher's LSD | CD<br>Control vs. Gαq/11beKO | 0.01405 |
| | | | | | | | | HFD<br>Control vs. Gαq/11beKO | 0.008760 |
| | | | | | | | | Control<br>CD vs. HFD | 0.1519 |
| | | | | | | | | Gαq/11beKO<br>CD vs. HFD | 0.1466 |

| | | | | | | | | | |
|---|---|---|---|---|---|---|---|---|---|
| (E) Partial pressure of carbon dioxide in control or $G\alpha_{q/11}^{beKO}$ mice before and after high fat diet exposure | Amount of dissolved carbon dioxide gas in blood plasma | 4 | n=7-11 | | | | | | |
| (F) Partial pressure in oxygen in control or $G\alpha_{q/11}^{beKO}$ mice before and after high fat diet exposure | Amount of dissolved oxygen gas in blood plasma | 4 | n=6-11 | | | | | | |
| (G) Bicarbonate levels in control or $G\alpha_{q/11}^{beKO}$ mice before and after high fat diet exposure | Amount of bicarbonate in blood plasma | 4 | n=7-11 | 2-way ANOVA | Treatment:<br>F (1, 33) = 0.3520<br>Genotype:<br>F (1, 33) = 6.178<br>Interaction:<br>F (1, 33) = 1.613 | Treatment:<br>0.5570<br>Genotype:<br>0.0182<br>Interaction:<br>0.2130 | Uncorrected Fisher's LSD | CD<br>Control vs. Gαq/11beKO<br><br>HFD<br>Control vs. Gαq/11beKO<br><br>Control<br>CD vs. HFD<br><br>Gαq/11beKO<br>CD vs. HFD | <br>0.1855<br><br><br>0.6438<br><br><br>0.1697<br><br><br>0.0450 |

| | | | | | | | | |
|---|---|---|---|---|---|---|---|---|
| (H) pH levels in control or $G\alpha_{q/11}^{beKO}$ mice before and after high fat diet exposure | Blood pH levels | 4 | n=7-11 | 2-way ANOVA | Treatment: $F (1, 34) = 0.05416$<br>Genotype: $F (1, 34) = 4.978$<br>Interaction: $F (1, 34) = 0.07792$ | Treatment: 0.8174<br>Genotype: 0.0324<br>Interaction: 0.7818 | Uncorrected Fisher's LSD | CD<br>Control vs. Gαq/11beKO<br><br>HFD<br>Control vs. Gαq/11beKO<br><br>Control<br>CD vs. HFD<br><br>Gαq/11beKO<br>CD vs. HFD |

### Figure S5

| Figure panel | Parameter | Number of groups | Group sizes | Test | Statistic | p value |
|---|---|---|---|---|---|---|
| (A) Levels of leptin in control or $G\alpha_{q/11}^{beKO}$ mice basal and after a 45-min 10% $CO_2$ exposure | Blood plasma leptin level | 4 | n=6-8 | 2-way ANOVA | Treatment: $F (1, 25) = 1.043$<br>Genotype: $F (1, 25) = 1.939$<br>Interaction: $F (1, 25) = 0.7317$ | Treatment: 0.3169<br>Genotype: 0.1760<br>Interaction: 0.4005 |
| (B) Levels of GIP in control or $G\alpha_{q/11}^{beKO}$ mice basal and after a 45-min 10% $CO_2$ exposure | Blood plasma GIP level | 4 | n=5-8 | 2-way ANOVA | Treatment: $F (1, 22) = 0.001445$<br>Genotype: $F (1, 22) = 3.052$<br>Interaction: $F (1, 22) = 0.07887$ | Treatment: 0.9700<br>Genotype: 0.0946<br>Interaction: 0.7815 |

| | | | | | | |
|---|---|---|---|---|---|---|
| (C) Levels of resistin in control or $G\alpha_{q/11}^{beKO}$ mice basal and after a 45-min 10% $CO_2$ exposure | Blood plasma resistin level | 4 | n=6-8 | 2-way ANOVA | Treatment: $F (1, 25) = 0.006041$<br>Genotype: $F (1, 25) = 3.702$<br>Interaction: $F (1, 25) = 3.237$ | Treatment: 0.9387<br>Genotype: 0.0658<br>Interaction: 0.0841 |
| (D) Levels of PP in control or $G\alpha_{q/11}^{beKO}$ mice basal and after a 45-min 10% $CO_2$ exposure | Blood plasma PP level | 4 | n=6-8 | 2-way ANOVA | Treatment: $F (1, 24) = 0.3728$<br>Genotype: $F (1, 25) = 1.939$<br>Interaction: $F (1, 24) = 0.7095$ | Treatment: 0.5472<br>Genotype: 0.4079<br>Interaction: 0.5596 |
| (E) Levels of c-peptid in control or $G\alpha_{q/11}^{beKO}$ mice basal and after a 45-min 10% $CO_2$ exposure | Blood plasma peptid level | 2 | n=6-8 | 2-way ANOVA | Treatment: $F (1, 25) = 0.4022$<br>Genotype: $F (1, 25) = 1.137$<br>Interaction: $F (1, 25) = 0.7317$ | Treatment: 0.5317<br>Genotype: 0.2966<br>Interaction: 0.5948 |
| (F) Levels of PYY in control or $G\alpha_{q/11}^{beKO}$ mice basal and after a 45-min 10% $CO_2$ exposure | Blood plasma PYY level | 4 | n=6-8 | 2-way ANOVA | Treatment: $F (1, 25) = 0.005766$<br>Genotype: $F (1, 25) = 0.2264$<br>Interaction: $F (1, 25) = 1.310$ | Treatment: 0.9401<br>Genotype: 0.6384<br>Interaction: 0.2633 |
| (G) Levels of amylin in control or $G\alpha_{q/11}^{beKO}$ mice basal and after a 45-min 10% $CO_2$ exposure | Blood plasma amylin level | 4 | n=6-8 | 2-way ANOVA | Treatment: $F (1, 24) = 1.639$<br>Genotype: $F (1, 24) = 1.933$<br>Interaction: $F (1, 24) = 0.1261$ | Treatment: 0.2127<br>Genotype: 0.1772<br>Interaction: 0.7256 |

| | | | | | | |
|---|---|---|---|---|---|---|
| (H) Levels of glucagon in control or $G\alpha_{q/11}^{beKO}$ mice basal and after a 45-min 10% $CO_2$ exposure | Blood plasma glucagon level | 4 | n=5-7 | 2-way ANOVA | Treatment: $F (1, 22) = 1.442$<br>Genotype: $F (1, 22) = 0.09409$Interaction: $F (1, 22) = 0.8389$ | Treatment: 0.2425<br>Genotype: 0.7619<br>Interaction: 0.3696 |
| (I) Basal levels of T3 in control or $G\alpha_{q/11}^{beKO}$ mice | Blood plasma T3 level | 2 | n=15 | Unpaired t-test | t=0.9471, df=28 | 0.3517 |
| (J) Basal levels of T4 in control or $G\alpha_{q/11}^{beKO}$ mice | Blood plasma T4 level | 2 | n=15 | Unpaired t-test | t=0.7210, df=28 | 0.4769 |
